# Reindeer effects on vegetation structure, community composition, and diversity of rich fens in a forest–tundra ecotone

**DOI:** 10.64898/2026.11.30.770103

**Authors:** Mika Jokikokko, Teemu Tahvanainen, Risto Virtanen

## Abstract

In tundra ecosystems shaped by a multi-millennial large-herbivore disturbance legacy, rapid climate warming alters vegetation structure and functioning, while reindeer may counteract these changes. Reindeer grazing has been found to suppress *Salix* shrubs with minor effects on plant community composition and diversity in northern Fennoscandian poor fens. However, it remains unclear whether comparable physiognomic and community-level responses prevail in arctic and subarctic rich fens and whether they differ between hydrologically distinct rich-fen vegetation types. We therefore compared decadal-scale reindeer grazing effects between brown-moss flark fens and *Sphagnum warnstorfii* fens, expecting stronger effects in the latter because they harbor a more abundant and diverse community of preferred reindeer forage plants such as forbs and *Salix* shrubs. We utilized a quasi-experimental setting of eight mires with 135 sample plots along the Finland–Norway border fence, which separates contrasting grazing regimes in a subarctic fell area. We analyzed data on physiognomic vegetation structure and communities, including vascular plants, bryophytes, and lichens. Reindeer grazing reduced forb height along with *Salix* cover and height but increased graminoid cover. The strongest responses occurred in *S. warnstorfii* fens, where grazing also reduced bryophyte layer thickness and *Sphagnum* cover. Nevertheless, community composition and diversity shifted only slightly, although variation among rich-fen types and plant groups indicated that environmental conditions modulated both physiognomic and compositional grazing responses. Notably, intensive grazing caused no substantial plant biodiversity loss even in *S. warnstorfii* fens. Our findings highlight the context-dependent community-level impacts of herbivore disturbance, even when its most pronounced effects are physiognomic and primarily involve dominant functional groups. Accounting for multi-taxon biodiversity across hydrologically diverse mire vegetation types and disturbance regimes is therefore essential for understanding climate change effects in tundra ecosystems.

## 1. Introduction

Since the Pleistocene, large-herbivore disturbance has shaped vegetation and maintained biodiversity (Olofsson & Post, 2018; Pärtel et al., 2005). Following megaherbivore extinctions, their role was assumed by reindeer/caribou *Rangifer tarandus* and muskoxen *Ovibos moschatus* in the Arctic (Olofsson & Post, 2018; Willerslev et al., 2014), and by livestock and haymaking in boreal and temperate regions, where traditional agricultural practices are reintroduced for conservation (Fjordheim et al., 2026; Pärtel et al., 2005). Rich fens are species-rich, minerotrophic mire habitats that are often managed by mowing (Fjordheim et al., 2026; Hájek et al., 2006; Hájková et al., 2022; Ross et al., 2019), but in arctic and subarctic Eurasia they are part of tundra ecosystems widely grazed by semi-domesticated reindeer. Reindeer grazing (hereafter used to encompass grazing, browsing, associated trampling and nutrient redistribution) affects tundra vegetation and ecosystem functioning. It typically reduces lichens, deciduous shrubs, and forbs but favors some grazing-tolerant graminoids (Bernes et al., 2015; Bråthen & Oksanen, 2001; Eskelinen & Oksanen, 2006), consequently driving shifts between lichen-, bryophyte-, and graminoid-dominated tundra states (Olofsson & Post, 2018; van der Wal, 2006) and counteracting climate-change-driven shrubification, treeline expansion, and biodiversity loss (Christie et al., 2015; Hagenberg et al., 2025; Kaarlejärvi et al., 2017; Olofsson & Post, 2018; Ramirez et al., 2024; Stark et al., 2026). In this study, we show how reindeer grazing effects differ between two hydrologically distinct rich-fen types, a comparison that remains unexplored despite the importance of mires as summer grazing habitats (Nieminen & Heiskari, 1989; Stark et al., 2023; Tarvainen et al., 2022).

In a rare study of poor tundra fens, experimental exclosure of reindeer increased *Salix* height, cover, and flowering, and bryophyte cover, whereas grazing outside of the exclosures favored *Carex* spp. and slightly higher vascular plant richness, but community-level responses remained undiscerned (Kitti et al., 2009; Kolari et al., 2019). Comparable patterns emerge from reindeer-exclusion studies in subantarctic South Georgia (Leader-Williams et al., 1987) and muskoxen-exclusion studies in arctic Greenland, which omitted detailed analyses of non-vascular plant communities but found that exclusion increased plant biomass, particularly of mosses, without affecting vascular plant diversity (Brockmann et al., 2026; Falk et al., 2015; Mosbacher et al., 2019). In rich fens, detailed evidence for disturbance effects on community composition and diversity comes almost exclusively from boreal and temperate regions, where mowing or grazing often alter community composition and increase diversity by suppressing overgrowth (Hájková et al., 2022; Middleton et al., 2006; Ross et al., 2019), with some studies suggesting stronger disturbance responses in shrub-rich lawn and hummock vegetation than in wet flark fens (Moen, 1990; Moen et al., 1999, 2012). Collectively, the documented effects of large herbivores in arctic and subarctic mires primarily involve dominant functional groups, but studies comparing community-level effects between rich fens characterized by diverse reindeer forage plants and other, typically wetter rich fens are lacking.

Here, we compare decadal-scale reindeer grazing effects between brown-moss flark fens and *Sphagnum warnstorfii* fens using a quasi-experimental setting created by the Finland–Norway border fence, which separates lightly grazed Norwegian and heavily grazed Finnish reindeer grazing regimes in a forest–tundra ecotone. Brown-moss flark fens comprise Cyperaceae-dominated flark and lower lawn surfaces typical of arctic and subarctic mires previously studied for large-herbivore effects (Brockmann et al., 2026; Falk et al., 2015; Kitti et al., 2009; Kolari et al., 2019; Mosbacher et al., 2019), whereas *S. warnstorfii* fens are characterized by an upper lawn surface that supports exceptionally diverse fen communities (Laitinen et al., 2024; Økland et al., 2001a; Peterka et al., 2017) with a variety of preferred reindeer forage plants, such as abundant forbs and *Salix* shrubs. Because grazing acts through multiple interacting disturbance mechanisms (Olofsson & Post, 2018; Tälle et al., 2016), we assess its net effects, without separating community resistance to disturbance from resilience. Specifically, we ask how grazing affects (1) physiognomic vegetation structure and major functional groups, (2) alpha and beta diversity, and (3) community composition, and whether these responses differ between the two rich-fen types. We hypothesized stronger grazing effects in *S. warnstorfii* fens, including greater reductions in the height and cover of shrubs, particularly *Salix* spp., forbs, and bryophytes, and larger changes in diversity and community composition than in brown-moss flark fens.

## 2. Materials and methods

### 2.1. Study area and site selection

We collected data from subarctic fell mires in a forest–tundra ecotone near Kilpisjärvi, northern Fennoscandia (Fig. 1a; 69.06°–69.11° N, 20.56°–20.95° E, WGS 84). The area is characterized by a subcontinental climate (Rivas-Martínez et al., 2011) with a mean annual temperature of −1.4°C and annual precipitation of 516 mm at the nearest weather station 480 m a.s.l. (Jokinen et al., 2021). Mountain birch *Betula pubescens* ssp. *czerepanovii* forests and tundra heaths are interspersed with fell mire patches that receive alkaline runoff from gently sloping terrain. The study mires encompass the northern oroboreal, orohemiarctic, and lower oroarctic zones (Ahti et al., 1968; Virtanen et al., 2016) at 510–778 m a.s.l. Reindeer herding and tourism dominate land use, and the core of the study area lies within the Malla Strict Nature Reserve (Fig. 1a). Grey-sided voles *Myodes rufocanus* and Norwegian lemmings *Lemmus lemmus* are the dominant small mammalian herbivores in the area, whereas mountain hares *Lepus timidus* are less frequent.

The area has been divided by a border fence since the mid-1950s (Fig. 1a), creating a quasi-experimental setting between contrasting Finnish and Norwegian reindeer grazing regimes (Hagenberg et al., 2025). Grazing pressure has been substantially higher on the entire Finnish side for the past two decades, because reindeer are concentrated there during summer and autumn, whereas the Norwegian side is used mainly during late autumn and winter at lower densities (Hagenberg et al., 2025). Estimated local summer densities on the Finnish side have been 9–17 reindeer/km^2^ (Kaarlejärvi et al., 2017), with nearly twice the Norwegian density at the herding-district scale and an even greater contrast within the study area (Hagenberg et al., 2025). Field observations confirm that summer grazing has remained extensive and relatively intense throughout the entire Finnish side of the study area (pers. obs. M. Jokikokko).

**Figure 1.**
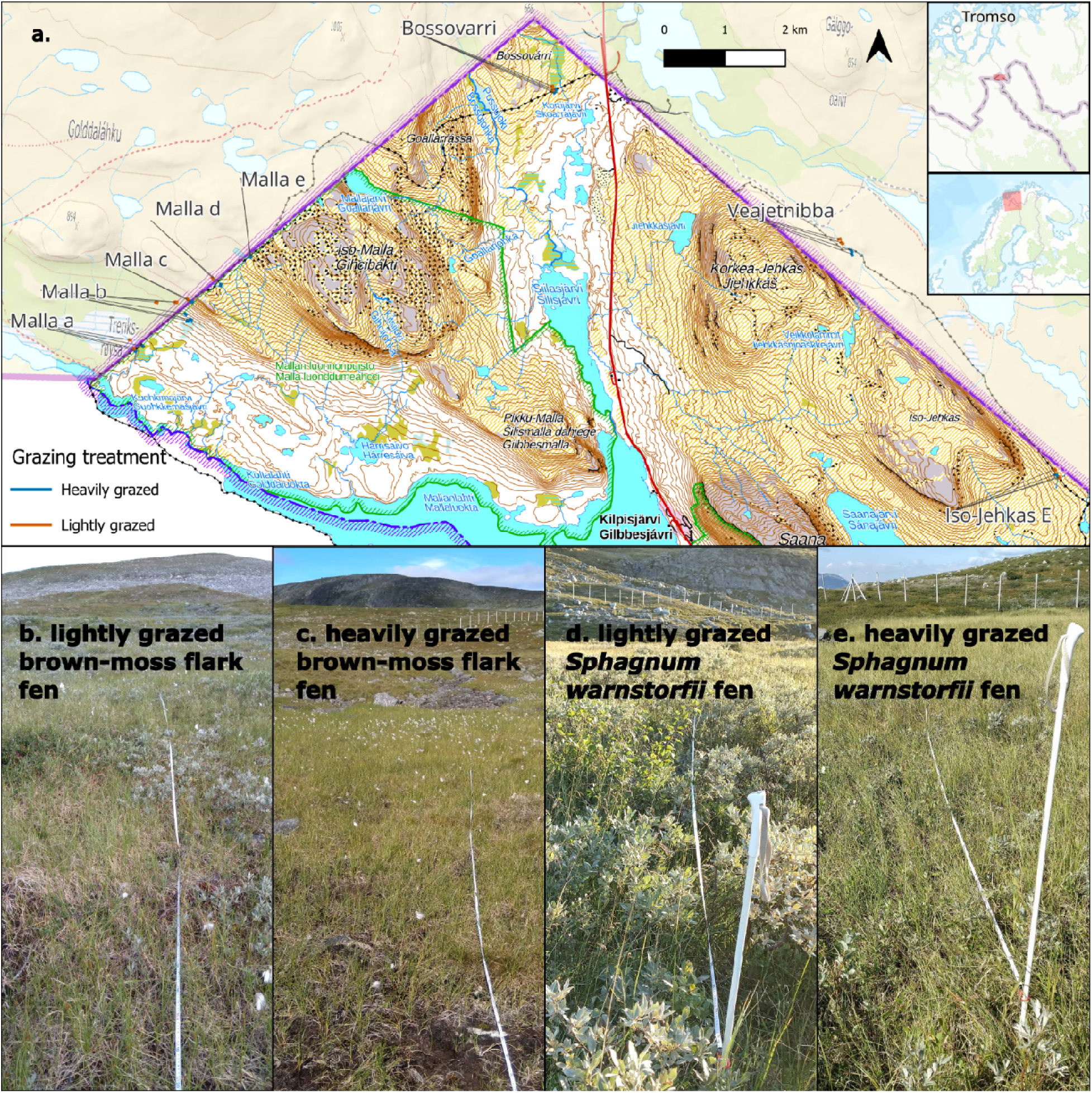
Study mires (including groups of small mire patches) and transects used for sample-plot placement along the fence separating heavily grazed Finnish and lightly grazed Norwegian reindeer grazing regimes (a). Examples of lightly and heavily grazed brown-moss flark fens (b–c; Malla d) and *Sphagnum warnstorfii* fens (d–e; Veajetnibba). Brown-moss flark fens were sampled at Bossovarri, Iso-Jehkas E, Malla c, and Malla d, and *S. warnstorfii* fens at Veajetnibba, Malla a, Malla b, and Malla e. In the basemap, Malla Strict Nature Reserve is outlined in green west of road E8 (red line). Basemaps © Maanmittauslaitos, Kartverket, and Esri 2026.

Along the fence, we selected eight mires with comparable environmental conditions on both sides of the fence, as confirmed by aerial photographs, field visits, and bedrock maps (Fig. 1a). Brown-moss flark fens and *S. warnstorfii* fens were both sampled from four mires. These rich-fen types followed the Finnish mire site type (MST) classification system (Eurola et al., 1984; Laitinen et al., 2024) but were adapted for the specific case of fell mires. They encompass the dominant fen vegetation of the study area, consisting predominantly of rich and intermediate fen vegetation, with a few moderately poor plots (Eurola et al., 1984). *S. warnstorfii* fens mostly align with the *Sphagno warnstorfii-Tomentypnion nitentis* alliance of the Braun-Blanquet classification, whereas brown-moss flark fens represent *Drepanocladion exannulati* with variation towards *Stygio-Caricion limosae* and *Caricion atrofusco-saxatilis* (Peterka et al., 2017). A full list of plant species occurrences in both MSTs is given in Table S1.

### 2.2. Data collection and preparation

We placed 1–3 transects (7.5–35 m long; 3–340 m from the fence) per grazing treatment within each mire. To account for fine-scale heterogeneity, 4–8 sample plots (0.25 m²) were placed at regular intervals along each transect, with minor adjustments for rocks. This yielded 8 sample plots per grazing treatment for each mire, except for Malla b (12 plots) and the heavily grazed sites in Malla e (7 plots), resulting in a total dataset of 135 sample plots. Fieldwork was carried out between 29 July and 5 August 2023, and between 8 July and 3 August 2024. All measurements for vegetation layer variables and collections of water samples were conducted in 2024. Fieldwork in Malla Strict Nature Reserve was conducted under Metsähallitus permit no. 123854.

#### 2.2.1. Community data, physiognomic vegetation structure and functional groups

All vascular plant, bryophyte, and lichen taxa (Table S1) within each sample plot were identified and species abundances were recorded with visual cover estimates. Critical identifications were confirmed microscopically. Because species covers were estimated independently, their total sum per plot may exceed 100%. Taxonomy and nomenclature follow FinBIF (2024). For the whole plant community, and separately for vascular plants and bryophytes, we calculated four alpha diversity metrics using the R package *vegan* version 2.7.3 (Oksanen et al., 2026): species richness, Shannon diversity, Simpson (i.e., Gini-Simpson) diversity and Pielou’s evenness.

To analyze physiognomic vegetation structure, we estimated the total covers and heights of vegetation layers (shrub, field, and bryophyte) and their subcomponents, as well as the cover of bare peat and major functional groups (Table S1). The shrub layer was characterized by its two dominant subcomponents, dwarf birch *Betula nana* and the grey willows (*Salix glauca*, *S. lanata, S. lapponum*, including hybrids). The field layer was divided into graminoids, forbs, and dwarf shrubs. To further characterize graminoid and bryophyte functional groups, graminoids were separated into Cyperaceae and Poaceae–Juncaceae, and bryophytes into liverworts, *Sphagnum*, branching (mostly pleurocarpous) mosses, and unbranching (mostly acrocarpous) mosses (Lett et al., 2022), and total covers were calculated for each group as the sum of species cover estimates (hereafter, cover sums), but capped at 100%. Vascular plant height was measured from the mire surface (i.e., the bryophyte layer surface) to the top of vegetative and reproductive structures, excluding distinct outliers (Pérez-Harguindeguy et al., 2013). Bryophyte layer thickness was measured from the peat surface, encompassing the photosynthetic, partially senesced, and structurally intact dead bryophyte portions and the scarce lichens in the sample plots.

#### 2.2.2. Environmental data

To characterize environmental conditions, we visually estimated the cover of distinct mire surface levels (hummock, lawn, and flark) and measured 11 environmental variables (Fig. 2). The covers of mire surface levels, peat depth (cm), canopy cover (%, estimated visually from a fisheye lens photograph), and water table level (WTL, cm) were recorded for every sample plot. WTL was measured relative to the bryophyte layer surface of the dominant mire surface level; if the water table was too low to be measured, it was recorded at the deepest possible value, corresponding to the bottom of the peat layer. Furthermore, we collected data on the chemical properties of the mire water as described in Supplementary Methods S1.

### 2.3. Statistical analysis

We conducted all analyses using R version 4.5.2 (R Core Team, 2025).

#### 2.3.1. Univariate analysis of vegetation structure, functional groups, and alpha diversity

We tested grazing effects on vegetation-layer, functional-group, and alpha-diversity variables (Section 2.2.1; Table S3) as a function of MST while accounting for environmental heterogeneity using a Bayesian modelling workflow with regularizing priors (Table S2), summarized below and described in detail in Supplementary Methods S2. Models were fitted and evaluated using the R packages *brms* version 2.23.0 (Bürkner, 2017, 2018) and *loo* version 2.9.0 (Vehtari et al., 2025).

To guide covariate selection, we conducted an exploratory PCA of environmental variables using the R package *vegan* version 2.7.3 (Oksanen et al., 2026). The PCA identified the poor–rich and microtopography gradients (Eurola et al., 1984; Økland et al., 2001a) separating the MSTs, while heavily grazed sites tended to occur under slightly wetter conditions; however, within-group variation remained substantial (Fig. 2). Consequently, candidate models included electrical conductivity (EC, µS/cm) and WTL as covariates. EC was chosen because it was measured more extensively than aerated pH or alkalinity, with which it was strongly correlated. Because exploratory analyses suggested non-additive relationships between WTL and several response variables across MST × grazing combinations, WTL was allowed to interact with MST and grazing, whereas EC was included only as an additive covariate. All models included mire and transect-within-mire group-level (“random”) intercepts.

**Figure 2.**
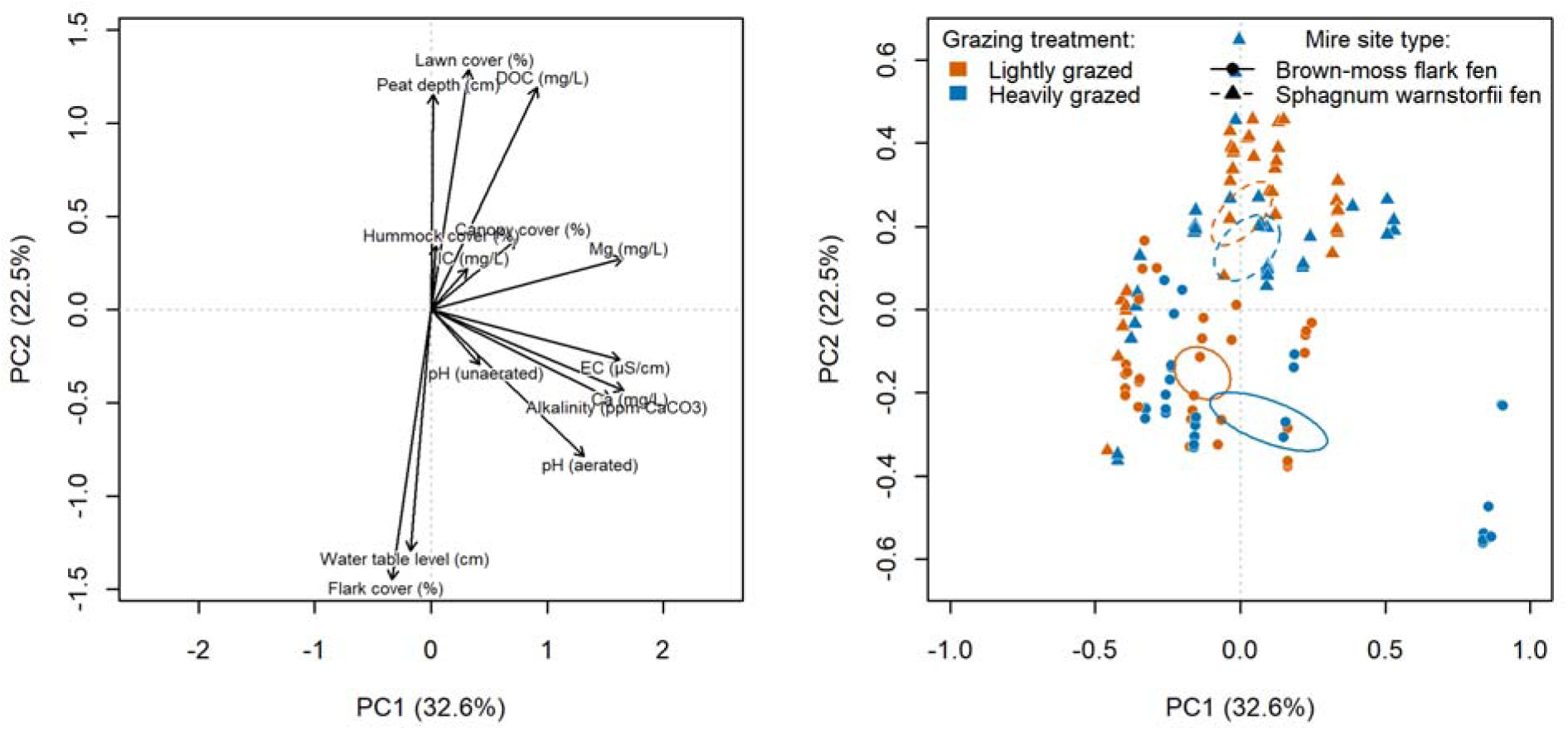
Principal component analysis (PCA) of 11 standardized environmental variables and the cover of three mire surface levels. The left panel shows variable loadings, and the right panel displays sample plots grouped by grazing treatments (lightly and heavily grazed) and mire site types (brown-moss flark fens and *Sphagnum warnstorfii* fens). Ellipses represent 95% confidence regions around group centroids. Axis labels indicate the proportion of variance explained by each principal component. PC1 primarily reflects environmental variation associated with the poor–rich vegetation gradient, whereas PC2 primarily reflects wetness and thus the microtopography gradient.

We assessed predictive performance across candidate models using cross-validation and constructed a weighted model ensemble. Further, we compared candidate models with a null model to evaluate whether predictor effects improved out-of-sample predictions for previously unobserved mires and to classify response variables according to the support for predictor effects (good, moderate, or no predictive performance; Table S3). Finally, grazing effects with their probabilities of direction (*pd*) were estimated as response-scale contrasts between grazing treatments using the predictive distribution of the model ensemble. To facilitate interpretation, we classified the effects into three categories: clear effects (*pd* ≥ 0.95 and good predictive performance as classified in Table S3), tentative effects (0.75 ≤ *pd* < 0.95 or *pd* ≥ 0.95 with moderate-to-no predictive performance, Table S3), and no effects (*pd* < 0.75).

#### 2.3.2. Multivariate analysis of community composition and beta diversity

To assess MST-specific grazing effects on community composition and beta diversity of the whole community, vascular plants, and bryophytes, we used PERMANOVA (Anderson, 2001) and PERMDISP (Anderson, 2006; Anderson et al., 2006), respectively. We used 9,999 permutations constrained within study mires to account for the hierarchical study design. In PERMANOVA, we used sequential tests in which MST was fitted first, followed by grazing treatment and their interaction; continuous abiotic covariates were excluded because they were strongly associated with MST (Fig. 2) and were therefore evaluated only within the Bayesian univariate modelling framework (Section 2.3.1; Supplementary Methods S2). In PERMDISP, beta diversity was quantified as multivariate dispersion (distance to the spatial median) within MST × grazing treatment groups, and overall and pairwise group differences in dispersion were assessed. Community composition patterns were further visualized using three-dimensional NMDS (stress < 0.20) based on square-root-transformed and Wisconsin double-standardized community data. All analyses were based on Bray-Curtis dissimilarities and conducted using the R package *vegan* version 2.7.3 (Oksanen et al., 2026).

Plant communities across the MST × grazing treatment groups were characterized using Indicator Species Analysis (De Cáceres et al., 2010; De Cáceres & Legendre, 2009; Dufrêne & Legendre, 1997) with the group-equalized IndVal.g index and the function *multipatt* from the R package *indicspecies* version 1.8.0 (De Cáceres & Legendre, 2009). Permutations (9,999) were constrained within study mires, following the PERMANOVA and PERMDISP analyses. Site-group combinations were restricted to ecologically meaningful pairings of one or two groups; combinations with mismatched grazing treatments across MSTs were excluded.

## 3. Results

Among physiognomic vegetation-structure variables, shrub-layer and grey-willow responses were the most pronounced, with grazing strongly reducing their cover in *S. warnstorfii* fens and height in both MSTs, especially in *S. warnstorfii* fens (Fig. 3f–i). In the field layer of both MSTs, grazing strongly reduced forb height (Fig. 3e) and increased graminoid cover, reflecting increases in both sedges and grasses in *S. warnstorfii* fens but only in sedges in brown-moss flark fens (Figs 3c–d and S2b). In the bryophyte layer, grazing decreased bryophyte layer thickness and *Sphagnum* cover in *S. warnstorfii* fens (Fig. 3a–b). All other grazing responses were tentative, including effects on dwarf birch cover and height (Fig. S1h–i), decreases in forb cover, field layer and graminoid heights in *S. warnstorfii* fens, and dwarf shrub height in brown-moss flark fens, together with increases in dwarf shrub cover in *S. warnstorfii* fens and field layer cover in brown-moss flark fens (Fig. S1b–g). In the bryophyte layer, tentative effects included increased cover of unbranching mosses in *S. warnstorfii* fens and of bare peat and branching mosses in brown-moss flark fens, together with decreased bryophyte layer cover in brown-moss flark fens and liverwort cover in both MSTs (Figs S1a, S2a, c–e). Liverwort cover may nevertheless have increased in the driest *S. warnstorfii* fen sites, where two other variables, shrub layer cover and dwarf birch height, showed tentative patterns of stronger decreases than in the wetter sites (Fig. S3a–c).

Grazing had no clear effects on alpha diversity or significant effects (*p* < 0.05) on beta diversity. However, in *S. warnstorfii* fens, grazing tended to increase bryophyte alpha diversity (Shannon, Simpson and Pielou’s evenness), resulting in weak whole-community patterns (Fig. 4), and pairwise comparisons suggested higher vascular-plant beta diversity in heavily than in lightly grazed sites (Fig. 5). For bryophytes, grazing also tended to increase species richness at drier sites in both MSTs and to decrease it at the wettest sites in *S. warnstorfii* fens (Fig. S3d).

Grazing had a small but significant (*p* < 0.05) effect on community composition, with significant differences in responses between the MSTs (Fig. 6). The NMDS ordination suggested that compositional differences between heavily and lightly grazed sites were greater in brown-moss flark fens for the whole community and bryophytes, whereas vascular plants appeared to show the opposite pattern, with somewhat greater separation between grazing treatments in *S. warnstorfii* fens (Fig. 6). In total, the MST × grazing groups were characterized by 23 indicator species (*p* < 0.05; Table 1), including five associated with grazing treatment across both MSTs, 17 specific to individual MST × grazing treatment groups, and one that distinguished the MSTs irrespective of grazing treatment. *Salix lapponum*, associated with lightly grazed sites, was the strongest individual indicator.

**Figure 3.**
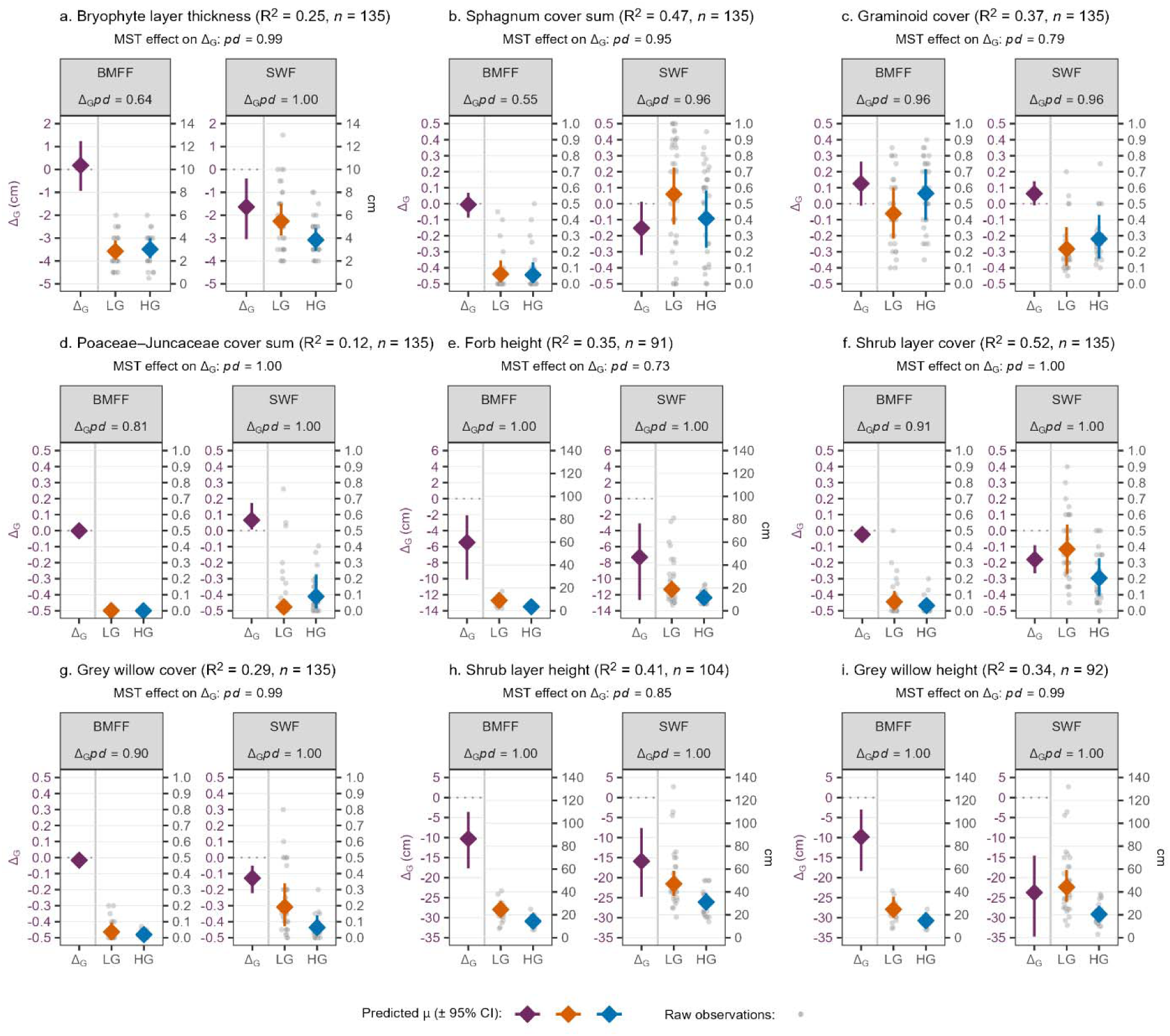
Effect of grazing (Δ_G_) on different physiognomic vegetation variables (covers and heights): bryophyte layer (a–b), field layer (c–e), and shrub layer (f–i). Only variables showing clear effects (probability of direction, *pd* ≥ 0.95, and good predictive performance, Table S3) are shown; the remaining variables are presented in Figs S1–S2. For each response variable, we present model predictions for heavily grazed (HG) and lightly grazed (LG) sites and their difference (Δ_G_ = HG − LG) within both mire site types (MSTs)—brown-moss flark fens (BMFFs) and *Sphagnum warnstorfii* fens (SWFs)—and the effect of MST on Δ_G_. R^2^ is the marginal Bayesian R^2^.

**Figure 4.**
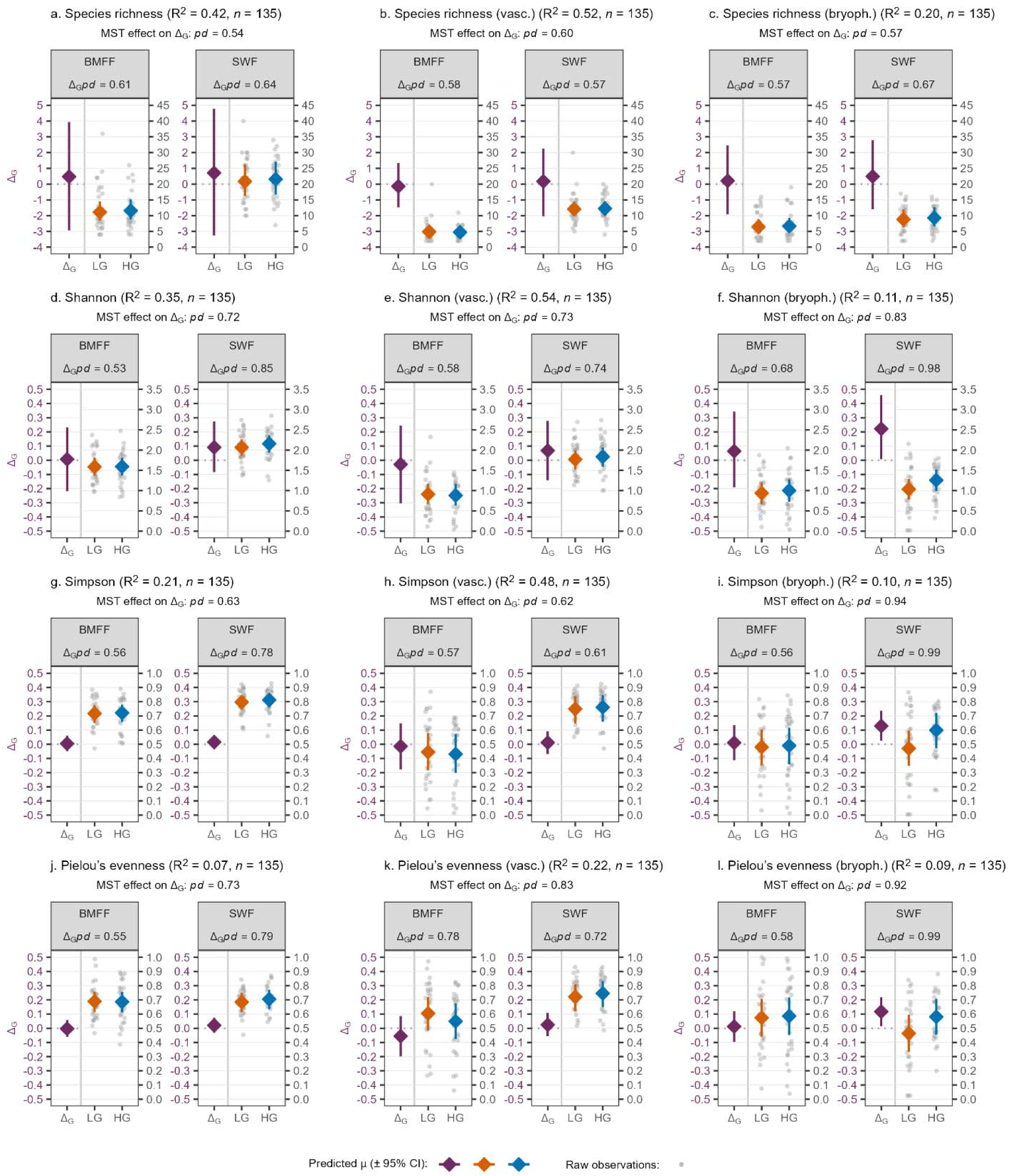
Effect of grazing (Δ_G_) on alpha diversity for the whole community (left), vascular plants (middle), and bryophytes (right): species richness (a–c), Shannon diversity index (d–f), Simpson diversity index (g–i), and Pielou’s evenness (j–l). Only tentative or no effects were observed (probability of direction*, pd* < 0.95, or *pd* ≥ 0.95 but with moderate-to-no predictive performance, Table S3). For each response variable, we present model predictions for heavily grazed (HG) and lightly grazed (LG) sites and their difference (Δ_G_ = HG − LG) within both mire site types (MSTs)—brown-moss flark fens (BMFFs) and *Sphagnum warnstorfii* fens (SWFs)—and the effect of MST on Δ_G_. R^2^ is the marginal Bayesian R^2^.

**Figure 5.**
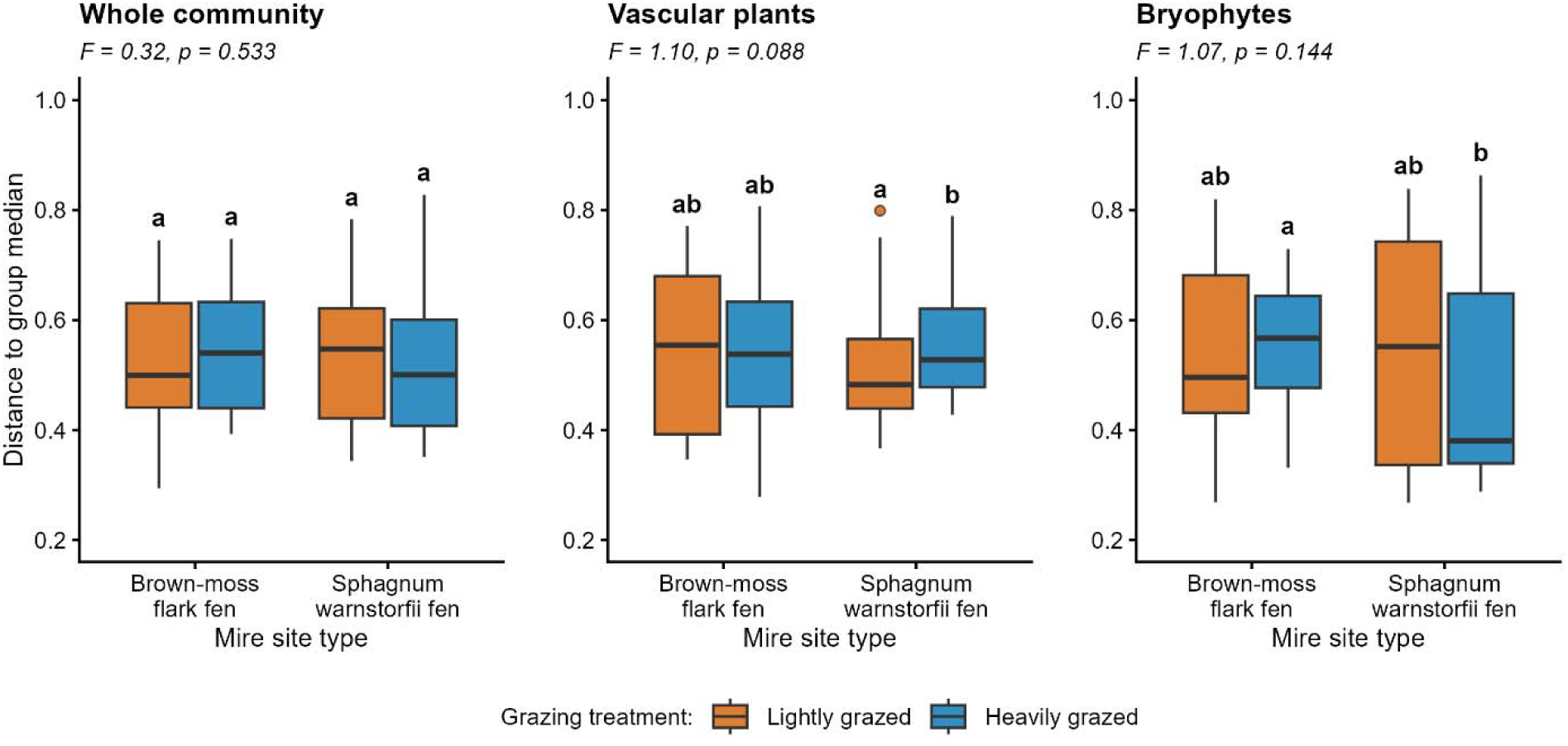
Effects of grazing on beta diversity for the whole community (left), vascular plants (middle), and bryophytes (right), quantified as the distance of individual sample plots to the median of their mire site type × grazing treatment group in multivariate space. Overall PERMDISP results are shown above the panels, and different letters denote significant (*p* < 0.05) pairwise differences in multivariate dispersion among groups; whiskers extend to a maximum of 1.5 × the interquartile range.

**Figure 6.**
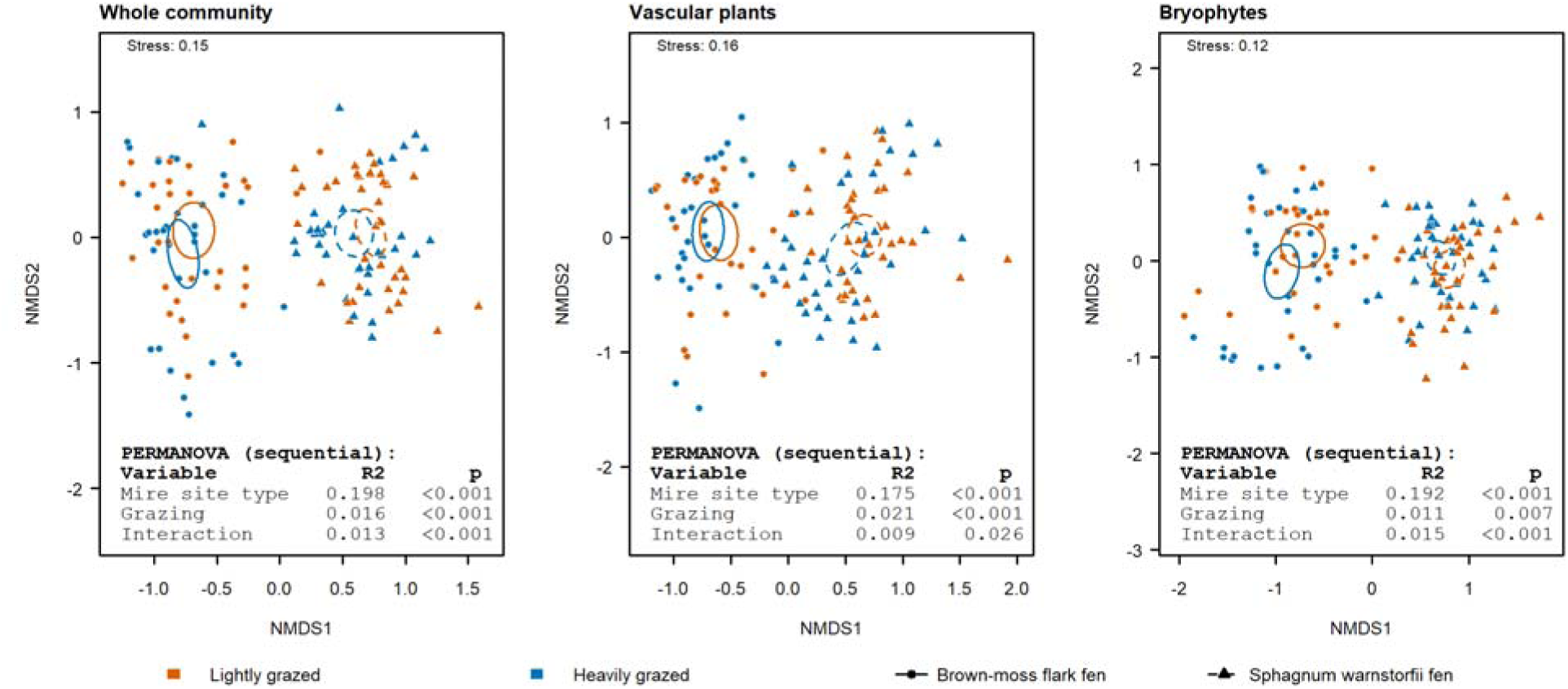
Effects of mire site type, grazing, and their interaction on whole-community (left), vascular plant (middle), and bryophyte (right) community composition, visualized using NMDS and tested with PERMANOVA. Points display sample plots grouped by grazing treatments (lightly and heavily grazed) and mire site types (brown-moss flark fens and *Sphagnum warnstorfii* fens). Ellipses denote 95% confidence regions around group centroids.

**Table 1.** Indicator species associated with different mire site type (MST) × grazing treatment groups (*p* < 0.05). A and B denote the specificity (positive predictive value) and sensitivity of a species as an indicator of a site group, respectively. √IV denotes the square root of the indicator value and equals the geometric mean of A and B. Species are ranked by decreasing √IV within groups.

| **Mire site type (MST)** | **Grazing treatment** | **Indicator species** | **A** | **B** | **√IV** | ***p*-value** |
|---|---|---|---|---|---|---|
| **Grazing indicators across both MSTs** |  |  |  |  |  |  |
|  | Lightly grazed | *Salix lapponum* | 0.83 | 0.65 | 0.73 | <0.001 |
|  |  | *Schljakovia kunzeana* | 0.90 | 0.25 | 0.47 | 0.011 |
|  |  | *Carex dioica* | 0.83 | 0.25 | 0.46 | 0.009 |
|  | Heavily grazed | *Thalictrum alpinum* | 0.95 | 0.18 | 0.41 | 0.003 |
|  |  | *Carex paupercula* | 0.95 | 0.12 | 0.34 | 0.013 |
| **Grazing indicators for brown-moss flark fens** |  |  |  |  |  |  |
|  | Lightly grazed | *Kiaeria glacialis* | 1.00 | 0.16 | 0.40 | 0.037 |
|  | Heavily grazed | *Sarmentypnum procerum* | 0.77 | 0.56 | 0.66 | 0.010 |
|  |  | *Scorpidium cossonii* | 1.00 | 0.28 | 0.53 | <0.001 |
|  |  | *Carex aquatilis × bigelowii* | 0.83 | 0.31 | 0.51 | 0.002 |
|  |  | *Sphagnum subsecundum* | 0.93 | 0.12 | 0.34 | 0.039 |
| **Grazing indicators for *Sphagnum warnstorfii* fens** |  |  |  |  |  |  |
|  | Lightly grazed | *Rubus chamaemorus* | 0.89 | 0.47 | 0.65 | <0.001 |
|  |  | *Empetrum nigrum* | 0.75 | 0.39 | 0.54 | 0.015 |
|  |  | *Equisetum fluviatile* | 0.92 | 0.25 | 0.48 | <0.001 |
|  |  | *Carex aquatilis* | 1.00 | 0.22 | 0.47 | 0.002 |
|  |  | *Sphagnum girgensohnii* | 0.80 | 0.22 | 0.42 | 0.027 |
|  |  | *Epilobium palustre* | 0.87 | 0.19 | 0.41 | 0.007 |
|  |  | *Equisetum sylvaticum* | 1.00 | 0.14 | 0.37 | 0.038 |
|  |  | *Sciuro-hypnum curtum* | 1.00 | 0.14 | 0.37 | 0.022 |
|  | Heavily grazed | *Campylium stellatum* | 0.89 | 0.34 | 0.55 | 0.032 |
|  |  | *Viola epipsila* | 0.82 | 0.34 | 0.53 | 0.025 |
|  |  | *Lophoziopsis* cf. *polaris* | 1.00 | 0.14 | 0.38 | 0.013 |
|  |  | *Plagiomnium ellipticum* | 1.00 | 0.11 | 0.34 | 0.038 |
| **Indicators for MSTs regardless of grazing treatment** |  |  |  |  |  |  |
| Brown-moss flark fens | Both | No indicators |  |  |  |  |
| *Sphagnum warnstorfii* fens | Both | *Carex vaginata* | 0.99 | 0.24 | 0.49 | 0.025 |

## 4. Discussion

Across both rich-fen types, decadal-scale reindeer grazing primarily affected dominant functional groups, particularly by suppressing *Salix* shrubs and favoring greater graminoid dominance, while community-level compositional effects remained moderate, echoing patterns previously reported from poor fens (Kitti et al., 2009; Kolari et al., 2019). Despite stronger physiognomic responses in *S. warnstorfii* fens than in brown-moss flark fens, differences in compositional responses between rich-fen types remained small. Still, we showed that local environmental conditions modulated both physiognomic and compositional grazing effects, as responses varied among rich-fen types and plant groups (Speed et al., 2010). Importantly, even intensive grazing in *S. warnstorfii* fens on Finnish summer ranges caused no substantial plant biodiversity loss, suggesting that a similar pattern may occur in other arctic and subarctic mire vegetation types.

### 4.1. Contemporary reindeer grazing as a regulator of subarctic fen vegetation

Observed physiognomic vegetation changes are likely explained by multiple disturbance mechanisms associated with reindeer grazing, particularly selective feeding of preferred forage plants such as *Salix* shrubs (Bråthen & Oksanen, 2001; Nieminen & Heiskari, 1989) and trampling (Egelkraut et al., 2020). The observed increase in graminoids is consistent with grazing promoting graminoids at the expense of forbs in both boreal–temperate rich fens and mineral-soil tundra (Bernes et al., 2015; Eskelinen & Oksanen, 2006; Middleton et al., 2006; Moen et al., 1999; Stammel et al., 2003). Under selective feeding of other functional plant groups, graminoids can also benefit from their high capacity for compensatory growth (Bråthen & Oksanen, 2001; Grogan & Zamin, 2018; van der Graaf et al., 2005) and trampling tolerance that is caused by the basal location of their apical meristems (Arnesen, 1999; Stammel et al., 2003; Striker et al., 2011). Trampling also contributed to the moderate reductions in *Sphagnum* cover and bryophyte layer thickness in *S. warnstorfii* fens (Arnesen, 1999; Egelkraut et al., 2020), as bryophytes are not preferred reindeer forage (Danell et al., 1994). Overall, the bryophyte layer appeared capable of withstanding intense grazing in this study, as well as elsewhere in poor fens (Kitti et al., 2009; Kolari et al., 2019).

While species diversity remained largely unaffected even under intense reindeer grazing near the fence, consistent with grazing effects previously reported in tundra mires (Brockmann et al., 2026; Kitti et al., 2009), grazing may have promoted bryophyte alpha diversity in our *S. warnstorfii* fens by reducing the dominance of competitive *Sphagnum* mosses (Bergamini et al., 2001; Mälson et al., 2010). The tentatively contrasting diversity responses of bryophytes and vascular plants in *S. warnstorfii* fens may reflect differences in the spatial scales at which diversity patterns appear due to differences in size-related traits and dispersal ability of species (Barton et al., 2013; Bergauer et al., 2022). Elsewhere, goose grazing has been shown to increase bryophyte alpha diversity while reducing beta diversity in arctic fens (Liu et al., 2024), whereas increases in beta diversity following herbivory-induced spatial heterogeneity are more commonly observed (Oldén & Halme, 2016; Tälle et al., 2016).

According to our results, local environmental conditions modulated compositional grazing effects, extending previous findings beyond arctic vascular plant communities (Speed et al., 2010). Most indicator species were associated with grazing treatments rather than rich-fen types alone and were consistent with the observed physiognomic vegetation-structure effects; most notably, *Salix lapponum* was the strongest indicator of lightly grazed sites (Kitti et al., 2009; Kolari et al., 2019). In *S. warnstorfii* fens, indicators of lightly grazed sites included *Sphagnum girgensohnii* and several forb species, including the important forage species *Equisetum fluviatile* (Tarvainen et al., 2022), consistent with the overall decline in *Sphagnum* mosses and forbs. Characteristic rich-fen brown mosses *Campylium stellatum* (in *S. warnstorfii* fens) and *Scorpidium cossonii* (in brown-moss flark fens) indicated heavily grazed sites, potentially reflecting trampling tolerance (Arnesen, 1999). Heavily grazed sites also tended to be slightly wetter than lightly grazed sites, as trampling can promote wetter conditions by suppressing bryophyte and peat layers (Menichino et al., 2019; Stammel et al., 2003), hence supporting the wet niche of these rich-fen brown mosses (Arnesen, 1999; Eurola et al., 1984; Laitinen et al., 2024).

### 4.2. Plant biodiversity maintenance on fens: grazing, mowing, trampling, and links to hydrological gradients and herbivore disturbance legacy

In principle, reindeer grazing is important for maintaining biodiversity by suppressing shrubification (Christie et al., 2015; Mekonnen et al., 2021; Villoslada et al., 2023), similarly to mowing in some boreal and temperate rich fens by preventing overgrowth and promoting the establishment of rich-fen specialist vascular plants (Hájková et al., 2022; Middleton et al., 2006; Moen et al., 2012; Ross et al., 2019). While our results align with this perspective by showing that reindeer suppress *Salix* shrubs and maintain diverse assemblages on a decadal timescale, the observed moderate effect sizes and differences in responses between rich-fen types suggest that long-term reindeer disturbance effects on fen biodiversity may be more strongly shaped by feedbacks involving hydrology, microclimate, and vegetation. This highlights the need to consider vegetation type when assessing herbivore impacts on plant biodiversity.

Although reindeer grazing shared some structural consequences with mowing through shrub suppression, we acknowledge that mowing and grazing represent fundamentally different disturbance regimes (Tälle et al., 2016), leading to different fen community composition (Hald & Vinther, 2000; Middleton et al., 2006; Moen et al., 1999; Stammel et al., 2003). In contrast to mowing, reindeer disturbance is not only selective feeding but also physical alteration of microtopography and bare surfaces through trampling. Indeed, many of the observed effects likely reflected trampling intensity, which can be an important regulator of dominant functional groups: strong trampling by muskoxen suppresses fen bryophytes, for example, whereas weaker trampling by geese favors bryophyte dominance (Brockmann et al., 2026; Falk et al., 2015; Madsen et al., 2011; Mosbacher et al., 2019; Sim et al., 2019); similarly, lichens are strongly suppressed by decadal-scale reindeer trampling in tundra heaths (Wallenius et al., 2025).

Herbivore disturbance, particularly trampling, may play an important role in the ongoing discussion regarding the environmental basis of mire vegetation gradients (Hájek et al., 2006; Laitinen et al., 2024; Økland et al., 2001a, 2001b). Interestingly, *S. warnstorfii* fens in the boreal zone are compositionally quite similar to rich *Picea abies* mires (or swamp forests) despite strong physiognomic differences (Laitinen, 2022), suggesting that pronounced physiognomic contrasts between tree-dominated and open rich fens in the boreal zone or between shrub-covered and open rich fens in subarctic mires may be accompanied by only modest compositional differentiation. This suggests that differences in compositional grazing responses among rich fens may be driven by hydrology-related factors rather than differences in shrub suppression; indeed, our results are consistent with the greater disturbance sensitivity of drier than wetter fens reported in some studies (Moen, 1990; Moen et al., 1999, 2012; Speed et al., 2010). Despite only modest effects on a decadal timescale, we hypothesize that wetter fens are shaped by long-term vegetation–hydrology feedbacks involving reindeer grazing, as they are dominated by more trampling-tolerant plant growth forms, including non-*Sphagnum* mosses and deep-rooted rhizomatous vascular plants (Arnesen, 1999; Speed et al., 2010). Yet, even with the deep historical legacy of large herbivores, truly long-term studies capturing the slow pace of herbivore-driven compositional change (Hájková et al., 2022; Olofsson & Post, 2018; Stark et al., 2023) remain lacking in tundra mires, where trampling might be a key regulator of hydrology and vegetation over millennial timescales, given the extremely slow peat accumulation.

In contrast to past climate fluctuations at millennial timescales, ongoing climate warming is rapidly altering large-scale climatic controls on species responses to hydrological gradients. Rich-fen specialists occupy a broader pH range in colder climates, likely owing to lower productivity and weaker competition (Hájek et al., 2022). In addition, northern rich fens are typically associated with more natural catchments, whereas hydrological alteration and nutrient inputs promote overgrowth in southern rich fens (Bergamini et al., 2009; Hájek et al., 2006). This contrast may partly explain the moderate compositional grazing effects observed here compared to the pronounced mowing effects reported in many previous studies (Hájková et al., 2022; Moen et al., 2012; Ross et al., 2019). However, the warming-induced increase in productivity that drives tundra shrubification will likely not only amplify the direct compositional effects of grazing through shrub suppression (Christie et al., 2015; Mekonnen et al., 2021; Villoslada et al., 2023) but also alter mire sensitivity to trampling and potential vegetation–hydrology feedbacks, underscoring the need to account for herbivore disturbance when interpreting the dynamics of arctic and subarctic mire plant communities under climate change.

In conclusion, our findings highlight the context dependency of community-level effects of herbivore disturbance, even when its most pronounced effects are physiognomic and primarily involve dominant functional groups. Our results underscore the need to evaluate multiple biodiversity components, including non-vascular plants, across hydrologically diverse mire vegetation types and disturbance regimes. Ultimately, recognizing how reindeer continue the multi-millennial legacy of large-herbivore disturbance is essential for understanding climate change effects in tundra ecosystems.

## Acknowledgements

This study was supported by the Kone Foundation (grant no. 202303348 to Mika Jokikokko) and the University of Oulu. We thank Helmi Köykkä for help in the field, Tarja Törmänen for laboratory measurements, Jarmo Laitinen for comments on the plan, and Kilpisjärvi Biological Station for support. We acknowledge CSC – IT Center for Science, Finland, for computational resources. We acknowledge the use of Microsoft Copilot and Google Gemini (accessed 2026) for language editing throughout the manuscript (including improvements to clarity, readability, paragraph structure, and argument flow), and for coding assistance (including code suggestions, troubleshooting, and support in developing analysis scripts); all AI-assisted text and code were critically reviewed, revised, and validated by the authors, who take full responsibility for the final manuscript, analyses, and code.

## Author contributions

Mika Jokikokko and Risto Virtanen conceptualized the study. Mika Jokikokko, Teemu Tahvanainen and Risto Virtanen designed the methodology. Mika Jokikokko led data collection and curated the data, conducted the investigation, performed the analyses, developed the software, validated and visualized the results, acquired funding and resources, administered the project, and wrote the original draft. Teemu Tahvanainen and Risto Virtanen supervised the work. All authors reviewed and edited the manuscript and approved the final version for publication.

## Data Availability Statement

Data files and R scripts (Anonymous, 2026) to replicate the results have been deposited at the Zenodo Digital Repository at https://doi.org/10.5281/ZENODO.24586327, with restricted access during the peer review process. They will be made publicly available upon acceptance for publication.

