## Supporting Information for "Reindeer effects on vegetation structure, community composition, and diversity of rich fens in a forest–tundra ecotone"

**Table S1. List of taxa, their functional groups and occurrence.** List of taxa (110 vascular plants, 108 bryophytes, and 2 lichens) in the community data, including their assigned functional groups and occurrence across mire site types (MSTs) and grazing treatments. Species identifications were based on taxonomic guides and revisions (Damsholt, 2009; Hallingbäck et al., 2006, 2008; Hämet-Ahti et al., 1998; Hedenäs, 2003, 2017, 2018; Hedenäs et al., 2014, 2020; Koponen et al., 2012; Laine et al., 2018; Lönnell et al., 2019; Mossberg & Stenberg, 2018; Stenroos et al., 2011). The “Community data name” used in the analyses includes taxa that could not be confidently identified to the species level; in such cases, the most specific taxonomic level reliably determined is given under “Scientific name”, accompanied by its “Identifier” code according to the official Finnish 2023 taxonomy (FinBIF, 2024). *Salix glauca × hastata* is sourced from the 2024 taxonomy (FinBIF, 2025), because it was not included in the 2023 taxonomy. Due to taxonomic uncertainties, records of *Lophozia ventricosa* coll. may include *Lophozia savicziae* (see Bakalin, 2000; Konstantinova & Vilnet, 2025), and records of *Carex aquatilis* × *bigelowii* may include *Carex concolor* (see Elven et al., 2022). Vascular plants and bryophytes were classified into functional groups based on taxonomy and life forms, which were also used to define vegetation layers, whereas lichens were excluded from the classification due to their scarcity. The functional groups for vascular plants comprise graminoids (subdivided into Cyperaceae and Poaceae–Juncaceae for detailed analysis), forbs (including the family Equisetaceae), dwarf shrubs (including the family Lycopodiaceae, which occurred on only one sample plot), and shrubs, within which dwarf birch *Betula nana* and the grey willows (comprising *Salix glauca*, *S. lanata*, *S. lapponum*, and their hybrids) were treated as separate functional entities, constituting together most of the shrub layer. Bryophyte groups follow a simplified classification adapted from Lett et al. (2022): liverworts, *Sphagnum*, branching mosses, and unbranching mosses (characterized by unbranched or sparsely branched shoots). Mean cover (%) and frequency (%) in the sample plots are presented for both MSTs (brown-moss flark fens and *Sphagnum warnstorfii* fens), showing values for all plots within the MST (ALL), heavily grazed sites (HG), and lightly grazed sites (LG). The dominant species of *S. warnstorfii* fens include *Sphagnum warnstorfii, Rhizomnium pseudopunctatum, Tomentypnum nitens, Aulacomnium palustre, Betula nana, Salix lapponum, S. glauca* and *Carex rostrata*. In contrast, typical dominant species in brown-moss flark fens are *Sarmentypnum sarmentosum, S. procerum, Scorpidium revolvens, S. scorpioides, S. cossonii, Loeskypnum badium, Paludella squarrosa, Carex rotundata, Eriophorum angustifolium, Trichophorum cespitosum, and Carex aquatilis* × *bigelowii.*

| Functional groups | Scientific name | Identifier | Community data name | Mean cover % (Frequency %) | | | | | |
| --- | --- | --- | --- | --- | --- | --- | --- | --- | --- |
|  |  |  |  | Brown-moss flark fens | | | *Sphagnum warnstorfii* fens | | |
|  |  |  |  | ALL | HG | LG | ALL | HG | LG |
| Vascular plants | | | | | | | | | |
| Graminoids; Poaceae–Juncaceae | *Agrostis mertensii* | MX.40590 | *Agrostis mertensii* | 0.0 (0) | 0.0 (0) | 0.0 (0) | 0.2 (13) | 0.4 (17) | 0.0 (8) |
| Forbs | *Alchemilla* sp. | MX.38874 | *Alchemilla* sp. | 0.0 (0) | 0.0 (0) | 0.0 (0) | 1.3 (21) | 0.6 (20) | 2.1 (22) |
| Dwarf shrubs | *Andromeda polifolia* | MX.38614 | *Andromeda polifolia* | 1.0 (31) | 0.5 (31) | 1.5 (31) | 1.1 (41) | 1.8 (63) | 0.4 (19) |
| Graminoids; Poaceae–Juncaceae | *Anthoxanthum nipponicum* | MX.40583 | *Anthoxanthum nipponicum* | 0.0 (2) | 0.0 (0) | 0.0 (3) | 0.1 (13) | 0.3 (17) | 0.0 (8) |
| Graminoids; Poaceae–Juncaceae | *Avenella flexuosa* | MX.40567 | *Avenella flexuosa* | 0.0 (0) | 0.0 (0) | 0.0 (0) | 1.9 (27) | 1.6 (26) | 2.3 (28) |
| Forbs | *Bartsia alpina* | MX.39654 | *Bartsia alpina* | 0.0 (0) | 0.0 (0) | 0.0 (0) | 0.1 (7) | 0.1 (9) | 0.1 (6) |
| Shrubs; Dwarf birch | *Betula nana* | MX.38004 | *Betula nana* | 0.6 (19) | 0.9 (25) | 0.4 (12) | 15.2 (79) | 12.3 (74) | 17.9 (83) |
| Forbs | *Bistorta vivipara* | MX.38232 | *Bistorta vivipara* | 0.1 (19) | 0.1 (16) | 0.1 (22) | 0.2 (20) | 0.3 (29) | 0.0 (11) |
| Graminoids; Poaceae–Juncaceae | *Calamagrostis phragmitoides* | MX.40834 | *Calamagrostis phragmitoides* | 0.0 (0) | 0.0 (0) | 0.0 (0) | 0.6 (8) | 1.1 (11) | 0.1 (6) |
| Forbs | *Caltha palustris* | MX.37863 | *Caltha palustris* | 0.0 (0) | 0.0 (0) | 0.0 (0) | 0.1 (1) | 0.0 (0) | 0.1 (3) |
| Graminoids; Cyperaceae | *Carex adelostoma* | MX.40393 | *Carex adelostoma* | 0.0 (2) | 0.0 (3) | 0.0 (0) | 0.1 (1) | 0.3 (3) | 0.0 (0) |
| Graminoids; Cyperaceae | *Carex aquatilis* | MX.40403 | *Carex aquatilis* | 0.0 (0) | 0.0 (0) | 0.0 (0) | 0.7 (11) | 0.0 (0) | 1.4 (22) |
| Graminoids; Cyperaceae | *Carex aquatilis* × *bigelowii* | MX.40404 | *Carex aquatilis* × *bigelowii* | 3.1 (19) | 5.5 (31) | 0.6 (6) | 0.2 (6) | 0.5 (11) | 0.0 (0) |
| Graminoids; Cyperaceae | *Carex bigelowii* | MX.40409 | *Carex bigelowii* | 3.1 (23) | 3.8 (22) | 2.4 (25) | 1.5 (14) | 1.8 (11) | 1.2 (17) |
| Graminoids; Cyperaceae | *Carex bigelowii* × *nigra* | MX.40410 | *Carex bigelowii* × *nigra* | 2.2 (8) | 3.1 (9) | 1.2 (6) | 0.0 (0) | 0.0 (0) | 0.0 (0) |
| Graminoids; Cyperaceae | *Carex canescens* | MX.40316 | *Carex canescens* | 0.0 (0) | 0.0 (0) | 0.0 (0) | 0.0 (1) | 0.0 (3) | 0.0 (0) |
| Graminoids; Cyperaceae | *Carex cespitosa* | MX.40415 | *Carex cespitosa* | 0.0 (0) | 0.0 (0) | 0.0 (0) | 0.4 (4) | 0.0 (0) | 0.7 (8) |
| Graminoids; Cyperaceae | *Carex dioica* | MX.40306 | *Carex dioica* | 0.3 (11) | 0.0 (6) | 0.6 (16) | 0.3 (24) | 0.2 (14) | 0.5 (33) |
| Graminoids; Cyperaceae | *Carex* sp. | MX.40288 | *Carex dioica/parallela* | 0.2 (6) | 0.4 (6) | 0.0 (6) | 0.0 (3) | 0.0 (6) | 0.0 (0) |
| Graminoids; Cyperaceae | *Carex lachenalii* | MX.40310 | *Carex lachenalii* | 0.0 (5) | 0.0 (6) | 0.0 (3) | 0.2 (7) | 0.2 (3) | 0.3 (11) |
| Graminoids; Cyperaceae | *Carex lasiocarpa* | MX.40337 | *Carex lasiocarpa* | 0.0 (0) | 0.0 (0) | 0.0 (0) | 0.4 (7) | 0.7 (11) | 0.1 (3) |
| Graminoids; Cyperaceae | *Carex nigra* subsp. *juncella* | MX.40419 | *Carex nigra* subsp. *juncella* | 0.0 (0) | 0.0 (0) | 0.0 (0) | 0.1 (1) | 0.3 (3) | 0.0 (0) |
| Graminoids; Cyperaceae | *Carex paupercula* | MX.40762 | *Carex paupercula* | 0.1 (6) | 0.2 (9) | 0.0 (3) | 0.2 (7) | 0.4 (14) | 0.0 (0) |
| Graminoids; Cyperaceae | *Carex rostrata* | MX.40341 | *Carex rostrata* | 1.6 (9) | 0.0 (0) | 3.2 (19) | 5.2 (39) | 6.0 (34) | 4.5 (44) |
| Graminoids; Cyperaceae | *Carex rotundata* | MX.40348 | *Carex rotundata* | 15.2 (66) | 15.1 (59) | 15.2 (72) | 0.0 (3) | 0.0 (3) | 0.0 (3) |
| Graminoids; Cyperaceae | *Carex saxatilis* | MX.40346 | *Carex saxatilis* | 0.2 (2) | 0.0 (0) | 0.3 (3) | 0.0 (0) | 0.0 (0) | 0.0 (0) |
| Graminoids; Cyperaceae | *Carex vaginata* | MX.40353 | *Carex vaginata* | 0.0 (2) | 0.0 (0) | 0.0 (3) | 1.7 (24) | 2.8 (29) | 0.6 (19) |
| Forbs | *Cerastium fontanum* | MX.38073 | *Cerastium fontanum* | 0.0 (0) | 0.0 (0) | 0.0 (0) | 0.0 (3) | 0.0 (0) | 0.0 (6) |
| Forbs | *Cirsium heterophyllum* | MX.39887 | *Cirsium heterophyllum* | 0.0 (0) | 0.0 (0) | 0.0 (0) | 0.9 (14) | 0.9 (17) | 1.0 (11) |
| Forbs | *Comarum palustre* | MX.38843 | *Comarum palustre* | 0.2 (9) | 0.1 (9) | 0.3 (9) | 2.0 (46) | 1.5 (51) | 2.5 (42) |
| Forbs | *Cornus suecica* | MX.39166 | *Cornus suecica* | 0.0 (0) | 0.0 (0) | 0.0 (0) | 0.0 (3) | 0.0 (6) | 0.0 (0) |
| Forbs | *Dactylorhiza maculata* | MX.4973227 | *Dactylorhiza maculata* | 0.0 (0) | 0.0 (0) | 0.0 (0) | 0.1 (6) | 0.1 (6) | 0.1 (6) |
| Graminoids; Poaceae–Juncaceae | *Deschampsia cespitosa* | MX.40564 | *Deschampsia cespitosa* | 0.0 (0) | 0.0 (0) | 0.0 (0) | 3.0 (30) | 0.9 (26) | 5.0 (33) |
| Dwarf shrubs | *Empetrum nigrum* | MX.38646 | *Empetrum nigrum* | 0.3 (3) | 0.0 (0) | 0.6 (6) | 3.4 (27) | 1.2 (14) | 5.5 (39) |
| Forbs | *Epilobium anagallidifolium* | MX.39113 | *Epilobium anagallidifolium* | 0.0 (2) | 0.0 (0) | 0.0 (3) | 0.2 (7) | 0.5 (11) | 0.0 (3) |
| Forbs | *Epilobium* sp. | MX.39087 | *Epilobium* cf. *hornemannii* | 0.0 (0) | 0.0 (0) | 0.0 (0) | 0.0 (4) | 0.0 (6) | 0.1 (3) |
| Forbs | *Epilobium* sp. | MX.39087 | *Epilobium* cf. *palustre* | 0.0 (0) | 0.0 (0) | 0.0 (0) | 0.0 (1) | 0.0 (3) | 0.0 (0) |
| Forbs | *Epilobium hornemannii* | MX.39110 | *Epilobium hornemannii* | 0.0 (0) | 0.0 (0) | 0.0 (0) | 0.0 (1) | 0.0 (3) | 0.0 (0) |
| Forbs | *Epilobium palustre* | MX.39105 | *Epilobium palustre* | 0.0 (0) | 0.0 (0) | 0.0 (0) | 0.1 (11) | 0.0 (3) | 0.2 (19) |
| Forbs | *Equisetum arvense* | MX.37721 | *Equisetum arvense* | 0.0 (5) | 0.0 (6) | 0.0 (3) | 0.0 (1) | 0.0 (3) | 0.0 (0) |
| Forbs | *Equisetum fluviatile* | MX.37717 | *Equisetum fluviatile* | 0.0 (0) | 0.0 (0) | 0.0 (0) | 0.3 (18) | 0.0 (11) | 0.5 (25) |
| Forbs | *Equisetum palustre* | MX.37718 | *Equisetum palustre* | 0.0 (2) | 0.0 (0) | 0.0 (3) | 0.2 (13) | 0.3 (17) | 0.2 (8) |
| Forbs | *Equisetum scirpoides* | MX.37716 | *Equisetum scirpoides* | 0.0 (2) | 0.0 (3) | 0.0 (0) | 0.0 (0) | 0.0 (0) | 0.0 (0) |
| Forbs | *Equisetum sylvaticum* | MX.37719 | *Equisetum sylvaticum* | 0.0 (0) | 0.0 (0) | 0.0 (0) | 0.1 (7) | 0.0 (0) | 0.3 (14) |
| Forbs | *Equisetum variegatum* | MX.37715 | *Equisetum variegatum* | 0.0 (2) | 0.0 (3) | 0.0 (0) | 0.0 (0) | 0.0 (0) | 0.0 (0) |
| Graminoids; Cyperaceae | *Eriophorum angustifolium* | MX.40258 | *Eriophorum angustifolium* | 7.4 (80) | 7.1 (84) | 7.7 (75) | 2.3 (41) | 3.1 (46) | 1.5 (36) |
| Graminoids; Cyperaceae | *Eriophorum vaginatum* | MX.40261 | *Eriophorum vaginatum* | 0.0 (0) | 0.0 (0) | 0.0 (0) | 0.5 (10) | 0.1 (3) | 0.8 (17) |
| Graminoids; Poaceae–Juncaceae | *Festuca rubra* | MX.40438 | *Festuca rubra* | 0.0 (0) | 0.0 (0) | 0.0 (0) | 0.0 (3) | 0.0 (3) | 0.1 (3) |
| Graminoids; Poaceae–Juncaceae | *Festuca vivipara* | MX.40446 | *Festuca vivipara* | 0.0 (0) | 0.0 (0) | 0.0 (0) | 0.1 (3) | 0.1 (6) | 0.0 (0) |
| Forbs | *Filipendula ulmaria* | MX.38795 | *Filipendula ulmaria* | 0.0 (0) | 0.0 (0) | 0.0 (0) | 0.2 (3) | 0.1 (3) | 0.2 (3) |
| Forbs | *Geranium sylvaticum* | MX.39138 | *Geranium sylvaticum* | 0.0 (0) | 0.0 (0) | 0.0 (0) | 0.6 (20) | 0.6 (20) | 0.6 (19) |
| Forbs | *Hieracium* sect. *Hieracium* | MX.42427 | *Hieracium* sect. *Hieracium* | 0.0 (0) | 0.0 (0) | 0.0 (0) | 0.0 (1) | 0.0 (0) | 0.0 (3) |
| Forbs | *Hieracium* sp. | MX.42420 | *Hieracium* sp. | 0.0 (2) | 0.0 (0) | 0.0 (3) | 0.1 (6) | 0.2 (9) | 0.0 (3) |
| Dwarf shrubs | *Huperzia selago* group | MX.37685 | *Huperzia selago* group | 0.0 (2) | 0.0 (0) | 0.0 (3) | 0.0 (0) | 0.0 (0) | 0.0 (0) |
| Graminoids; Poaceae–Juncaceae | *Juncus biglumis* | MX.40224 | *Juncus biglumis* | 0.0 (2) | 0.0 (0) | 0.0 (3) | 0.0 (1) | 0.0 (0) | 0.0 (3) |
| Graminoids; Poaceae–Juncaceae | *Juncus filiformis* | MX.40196 | *Juncus filiformis* | 0.0 (0) | 0.0 (0) | 0.0 (0) | 1.5 (15) | 2.3 (20) | 0.8 (11) |
| Graminoids; Poaceae–Juncaceae | *Luzula parviflora* | MX.40240 | *Luzula parviflora* | 0.0 (0) | 0.0 (0) | 0.0 (0) | 0.0 (1) | 0.0 (3) | 0.0 (0) |
| Graminoids; Poaceae–Juncaceae | *Luzula sudetica* | MX.40233 | *Luzula sudetica* | 0.0 (0) | 0.0 (0) | 0.0 (0) | 0.0 (4) | 0.1 (9) | 0.0 (0) |
| Forbs | *Lysimachia europaea* | MX.38676 | *Lysimachia europaea* | 0.0 (0) | 0.0 (0) | 0.0 (0) | 0.0 (6) | 0.0 (6) | 0.1 (6) |
| Forbs | *Melampyrum sylvaticum* | MX.39632 | *Melampyrum sylvaticum* | 0.0 (0) | 0.0 (0) | 0.0 (0) | 0.1 (4) | 0.1 (3) | 0.1 (6) |
| Forbs | *Micranthes stellaris* | MX.38720 | *Micranthes stellaris* | 0.0 (0) | 0.0 (0) | 0.0 (0) | 0.0 (1) | 0.0 (0) | 0.0 (3) |
| Graminoids; Poaceae–Juncaceae | *Nardus stricta* | MX.40645 | *Nardus stricta* | 0.0 (0) | 0.0 (0) | 0.0 (0) | 1.2 (14) | 1.7 (23) | 0.7 (6) |
| Forbs | *Neottia cordata* | MX.40043 | *Neottia cordata* | 0.0 (0) | 0.0 (0) | 0.0 (0) | 0.0 (3) | 0.0 (0) | 0.1 (6) |
| Forbs | *Omalotheca norvegica* | MX.39755 | *Omalotheca norvegica* | 0.0 (0) | 0.0 (0) | 0.0 (0) | 0.0 (1) | 0.0 (0) | 0.0 (3) |
| Forbs | *Omalotheca supina* | MX.39756 | *Omalotheca supina* | 0.0 (0) | 0.0 (0) | 0.0 (0) | 0.0 (4) | 0.1 (9) | 0.0 (0) |
| Forbs | *Pedicularis lapponica* | MX.39661 | *Pedicularis lapponica* | 0.0 (0) | 0.0 (0) | 0.0 (0) | 0.0 (4) | 0.0 (3) | 0.1 (6) |
| Forbs | *Pedicularis sceptrum-carolinum* | MX.39656 | *Pedicularis sceptrum-carolinum* | 0.0 (0) | 0.0 (0) | 0.0 (0) | 0.0 (3) | 0.0 (3) | 0.0 (3) |
| Forbs | *Pedicularis* sp. | MX.39655 | *Pedicularis* sp. | 0.0 (0) | 0.0 (0) | 0.0 (0) | 0.0 (1) | 0.0 (0) | 0.0 (3) |
| Dwarf shrubs | *Phyllodoce caerulea* | MX.38609 | *Phyllodoce caerulea* | 0.0 (0) | 0.0 (0) | 0.0 (0) | 0.0 (1) | 0.0 (0) | 0.1 (3) |
| Forbs | *Pinguicula alpina* | MX.39685 | *Pinguicula alpina* | 0.0 (0) | 0.0 (0) | 0.0 (0) | 0.0 (1) | 0.0 (0) | 0.0 (3) |
| Forbs | *Pinguicula vulgaris* | MX.39687 | *Pinguicula vulgaris* | 0.0 (5) | 0.0 (3) | 0.0 (6) | 0.1 (3) | 0.1 (3) | 0.0 (3) |
| Forbs | *Pyrola minor* | MX.38626 | *Pyrola minor* | 0.0 (0) | 0.0 (0) | 0.0 (0) | 0.0 (1) | 0.0 (3) | 0.0 (0) |
| Forbs | *Pyrola rotundifolia* | MX.38630 | *Pyrola rotundifolia* | 0.0 (2) | 0.0 (0) | 0.0 (3) | 0.0 (1) | 0.0 (3) | 0.0 (0) |
| Forbs | *Ranunculus acris* | MX.37897 | *Ranunculus acris* | 0.0 (0) | 0.0 (0) | 0.0 (0) | 0.0 (1) | 0.1 (3) | 0.0 (0) |
| Forbs | *Ranunculus acris* group | MX.4972568 | *Ranunculus acris* group | 0.0 (0) | 0.0 (0) | 0.0 (0) | 0.1 (6) | 0.0 (0) | 0.1 (11) |
| Forbs | *Ranunculus subborealis* | MX.37900 | *Ranunculus subborealis* | 0.0 (0) | 0.0 (0) | 0.0 (0) | 0.5 (20) | 0.9 (20) | 0.1 (19) |
| Forbs | *Rhodiola rosea* | MX.38757 | *Rhodiola rosea* | 0.0 (2) | 0.0 (0) | 0.0 (3) | 0.1 (1) | 0.0 (0) | 0.3 (3) |
| Forbs | *Rubus chamaemorus* | MX.38797 | *Rubus chamaemorus* | 0.0 (0) | 0.0 (0) | 0.0 (0) | 2.9 (37) | 0.6 (26) | 5.1 (47) |
| Forbs | *Rumex lapponicus* | MX.38283 | *Rumex lapponicus* | 0.0 (0) | 0.0 (0) | 0.0 (0) | 0.0 (1) | 0.0 (0) | 0.1 (3) |
| Shrubs; Grey willows | *Salix* sp. | MX.38527 | *Salix* cf. *glauca* × *hastata* | 0.0 (0) | 0.0 (0) | 0.0 (0) | 0.1 (3) | 0.3 (6) | 0.0 (0) |
| Shrubs; Grey willows | *Salix glauca* | MX.38541 | *Salix glauca* | 0.0 (0) | 0.0 (0) | 0.0 (0) | 0.0 (1) | 0.1 (3) | 0.0 (0) |
| Shrubs; Grey willows | *Salix glauca* subsp. *glauca* | MX.38542 | *Salix glauca* subsp. *glauca* | 0.7 (9) | 0.1 (3) | 1.2 (16) | 5.0 (49) | 2.1 (43) | 7.8 (56) |
| Shrubs; Grey willows | *Salix glauca* subsp. *stipulifera* | MX.38543 | *Salix glauca* subsp. *stipulifera* | 0.0 (0) | 0.0 (0) | 0.0 (0) | 0.4 (6) | 0.0 (3) | 0.7 (8) |
| Shrubs | *Salix hastata* | MX.38576 | *Salix hastata* | 0.2 (2) | 0.5 (3) | 0.0 (0) | 0.0 (0) | 0.0 (0) | 0.0 (0) |
| Shrubs | *Salix hastata* subsp. *hastata* | MX.38577 | *Salix hastata* subsp. *hastata* | 0.0 (0) | 0.0 (0) | 0.0 (0) | 1.5 (14) | 2.1 (20) | 0.9 (8) |
| Dwarf shrubs | *Salix herbacea* | MX.38537 | *Salix herbacea* | 0.2 (3) | 0.3 (3) | 0.0 (3) | 0.0 (1) | 0.0 (3) | 0.0 (0) |
| Shrubs; Grey willows | *Salix lanata* | MX.38547 | *Salix lanata* | 0.0 (2) | 0.1 (3) | 0.0 (0) | 0.9 (4) | 0.0 (3) | 1.7 (6) |
| Shrubs; Grey willows | *Salix lapponum* | MX.38581 | *Salix lapponum* | 2.6 (45) | 0.9 (34) | 4.2 (56) | 8.4 (61) | 2.8 (49) | 13.8 (72) |
| Shrubs | *Salix myrsinites* | MX.38540 | *Salix myrsinites* | 0.4 (6) | 0.8 (9) | 0.1 (3) | 0.0 (0) | 0.0 (0) | 0.0 (0) |
| Shrubs | *Salix phylicifolia* | MX.38550 | *Salix phylicifolia* | 0.0 (2) | 0.1 (3) | 0.0 (0) | 0.5 (6) | 0.0 (3) | 0.9 (8) |
| Dwarf shrubs | *Salix reticulata* | MX.38536 | *Salix reticulata* | 0.0 (3) | 0.0 (6) | 0.0 (0) | 0.0 (0) | 0.0 (0) | 0.0 (0) |
| Forbs | *Saussurea alpina* | MX.39878 | *Saussurea alpina* | 0.0 (0) | 0.0 (0) | 0.0 (0) | 2.5 (48) | 2.4 (49) | 2.6 (47) |
| Forbs | *Scorzoneroides autumnalis* | MX.39917 | *Scorzoneroides autumnalis* | 0.0 (0) | 0.0 (0) | 0.0 (0) | 0.3 (10) | 0.6 (9) | 0.1 (11) |
| Forbs | *Selaginella selaginoides* | MX.37706 | *Selaginella selaginoides* | 0.0 (2) | 0.0 (0) | 0.0 (3) | 0.1 (30) | 0.1 (31) | 0.1 (28) |
| Forbs | *Solidago virgaurea* | MX.39727 | *Solidago virgaurea* | 0.0 (2) | 0.0 (0) | 0.0 (3) | 0.7 (20) | 0.5 (14) | 1.0 (25) |
| Forbs | *Stellaria borealis* | MX.38057 | *Stellaria borealis* | 0.0 (0) | 0.0 (0) | 0.0 (0) | 0.0 (3) | 0.0 (0) | 0.0 (6) |
| Forbs | *Taraxacum* sp. | MX.42419 | *Taraxacum* sp. | 0.1 (3) | 0.0 (0) | 0.2 (6) | 0.3 (18) | 0.3 (14) | 0.4 (22) |
| Forbs | *Thalictrum alpinum* | MX.37942 | *Thalictrum alpinum* | 0.3 (2) | 0.6 (3) | 0.0 (0) | 0.3 (20) | 0.5 (31) | 0.1 (8) |
| Forbs | *Tofieldia pusilla* | MX.40001 | *Tofieldia pusilla* | 0.0 (0) | 0.0 (0) | 0.0 (0) | 0.0 (1) | 0.1 (3) | 0.0 (0) |
| Graminoids; Cyperaceae | *Trichophorum cespitosum* | MX.40253 | *Trichophorum cespitosum* | 14.9 (45) | 14.6 (53) | 15.2 (38) | 0.8 (10) | 1.7 (20) | 0.0 (0) |
| Forbs | *Trollius europaeus* | MX.37857 | *Trollius europaeus* | 0.0 (0) | 0.0 (0) | 0.0 (0) | 0.1 (6) | 0.0 (3) | 0.2 (8) |
| Dwarf shrubs | *Vaccinium microcarpum* | MX.38619 | *Vaccinium microcarpum* | 0.0 (2) | 0.0 (3) | 0.0 (0) | 0.0 (6) | 0.0 (3) | 0.0 (8) |
| Dwarf shrubs | *Vaccinium myrtillus* | MX.38622 | *Vaccinium myrtillus* | 0.0 (0) | 0.0 (0) | 0.0 (0) | 0.1 (7) | 0.3 (11) | 0.0 (3) |
| Dwarf shrubs | *Vaccinium oxycoccos* | MX.38618 | *Vaccinium oxycoccos* | 0.0 (0) | 0.0 (0) | 0.0 (0) | 0.0 (7) | 0.0 (3) | 0.0 (11) |
| Dwarf shrubs | *Vaccinium uliginosum* | MX.38621 | *Vaccinium uliginosum* | 0.0 (2) | 0.1 (3) | 0.0 (0) | 3.5 (52) | 3.4 (57) | 3.5 (47) |
| Dwarf shrubs | *Vaccinium vitis-idaea* | MX.38620 | *Vaccinium vitis-idaea* | 0.0 (0) | 0.0 (0) | 0.0 (0) | 0.2 (11) | 0.1 (9) | 0.2 (14) |
| Graminoids; Poaceae–Juncaceae | *Vahlodea atropurpurea* | MX.40569 | *Vahlodea atropurpurea* | 0.0 (2) | 0.0 (0) | 0.0 (3) | 0.1 (7) | 0.1 (9) | 0.0 (6) |
| Forbs | *Viola biflora* | MX.38335 | *Viola biflora* | 0.0 (0) | 0.0 (0) | 0.0 (0) | 0.9 (18) | 0.7 (23) | 1.1 (14) |
| Forbs | *Viola epipsila* | MX.38332 | *Viola epipsila* | 0.0 (3) | 0.0 (6) | 0.0 (0) | 1.3 (24) | 2.2 (34) | 0.4 (14) |
| Forbs | *Viola palustris* | MX.38331 | *Viola palustris* | 0.0 (2) | 0.0 (0) | 0.0 (3) | 0.0 (0) | 0.0 (0) | 0.0 (0) |
| Bryophytes | | | | | | | | | |
| Liverworts | *Aneura pinguis* | MX.44241 | *Aneura pinguis* | 0.0 (2) | 0.0 (0) | 0.0 (3) | 0.0 (4) | 0.0 (0) | 0.0 (8) |
| Liverworts | *Anthelia juratzkana* | MX.44243 | *Anthelia juratzkana* | 0.0 (3) | 0.0 (6) | 0.0 (0) | 0.1 (3) | 0.1 (3) | 0.1 (3) |
| Branching mosses | *Aulacomnium palustre* | MX.43805 | *Aulacomnium palustre* | 0.0 (0) | 0.0 (0) | 0.0 (0) | 6.0 (39) | 4.8 (34) | 7.3 (44) |
| Liverworts | *Barbilophozia hatcheri* | MX.44253 | *Barbilophozia hatcheri* | 0.0 (0) | 0.0 (0) | 0.0 (0) | 0.0 (1) | 0.0 (3) | 0.0 (0) |
| Liverworts | *Barbilophozia lycopodioides* | MX.44255 | *Barbilophozia lycopodioides* | 0.0 (0) | 0.0 (0) | 0.0 (0) | 0.1 (7) | 0.0 (9) | 0.2 (6) |
| Branching mosses | *Brachythecium turgidum* | MX.43830 | *Brachythecium turgidum* | 0.0 (0) | 0.0 (0) | 0.0 (0) | 0.0 (1) | 0.0 (3) | 0.0 (0) |
| Branching mosses | *Campylium protensum* | MX.43489 | *Campylium protensum* | 0.0 (0) | 0.0 (0) | 0.0 (0) | 0.0 (1) | 0.0 (3) | 0.0 (0) |
| Branching mosses | *Campylium stellatum* | MX.43490 | *Campylium stellatum* | 0.0 (3) | 0.0 (3) | 0.0 (3) | 1.4 (27) | 2.5 (34) | 0.3 (19) |
| Liverworts | *Cephalozia ambigua* | MX.44269 | *Cephalozia ambigua* | 0.1 (12) | 0.0 (9) | 0.1 (16) | 0.0 (1) | 0.0 (3) | 0.0 (0) |
| Liverworts | *Cephalozia bicuspidata* | MX.44270 | *Cephalozia bicuspidata* | 0.1 (8) | 0.1 (3) | 0.1 (12) | 0.0 (4) | 0.0 (9) | 0.0 (0) |
| Liverworts | *Cephalozia* sp. | MX.44135 | *Cephalozia* cf. *ambigua* | 0.0 (0) | 0.0 (0) | 0.0 (0) | 0.0 (1) | 0.0 (3) | 0.0 (0) |
| Liverworts | *Cephaloziaceae* sp. | MX.212984 | *Cephalozia/Fuscocephaloziopisis* sp. | 0.0 (2) | 0.0 (0) | 0.0 (3) | 0.0 (0) | 0.0 (0) | 0.0 (0) |
| Liverworts | *Cephaloziella rubella* | MX.44285 | *Cephaloziella rubella* | 0.0 (2) | 0.0 (0) | 0.0 (3) | 0.0 (0) | 0.0 (0) | 0.0 (0) |
| Unbranching mosses | *Cinclidium stygium* | MX.43497 | *Cinclidium stygium* | 0.9 (16) | 1.0 (19) | 0.8 (12) | 0.0 (0) | 0.0 (0) | 0.0 (0) |
| Unbranching mosses | *Cinclidium subrotundum* | MX.43498 | *Cinclidium subrotundum* | 0.0 (2) | 0.0 (0) | 0.0 (3) | 0.0 (0) | 0.0 (0) | 0.0 (0) |
| Unbranching mosses | *Conostomum tetragonum* | MX.43507 | *Conostomum tetragonum* | 0.0 (5) | 0.0 (6) | 0.0 (3) | 0.0 (0) | 0.0 (0) | 0.0 (0) |
| Unbranching mosses | *Dicranum angustum* | MX.43538 | *Dicranum angustum* | 0.0 (0) | 0.0 (0) | 0.0 (0) | 0.0 (6) | 0.0 (3) | 0.0 (8) |
| Unbranching mosses | *Dicranum bonjeanii* | MX.43540 | *Dicranum bonjeanii* | 0.0 (0) | 0.0 (0) | 0.0 (0) | 0.0 (8) | 0.0 (6) | 0.1 (11) |
| Unbranching mosses | *Dicranum majus* | MX.43551 | *Dicranum majus* | 0.0 (0) | 0.0 (0) | 0.0 (0) | 0.0 (1) | 0.0 (3) | 0.0 (0) |
| Unbranching mosses | *Dicranum scoparium* | MX.43554 | *Dicranum scoparium* | 0.0 (0) | 0.0 (0) | 0.0 (0) | 0.2 (8) | 0.0 (3) | 0.4 (14) |
| Unbranching mosses | *Dicranum* sp. | MX.43427 | *Dicranum* sp. | 0.0 (0) | 0.0 (0) | 0.0 (0) | 0.0 (1) | 0.0 (3) | 0.0 (0) |
| Unbranching mosses | *Diobelonella palustris* | MX.200483 | *Diobelonella palustris* | 0.0 (0) | 0.0 (0) | 0.0 (0) | 0.0 (1) | 0.0 (3) | 0.0 (0) |
| Branching mosses | *Drepanocladus trifarius* | MX.200515 | *Drepanocladus trifarius* | 0.9 (11) | 0.3 (6) | 1.5 (16) | 0.0 (0) | 0.0 (0) | 0.0 (0) |
| Unbranching mosses | *Fissidens osmundoides* | MX.43609 | *Fissidens osmundoides* | 0.0 (3) | 0.0 (0) | 0.0 (6) | 0.0 (0) | 0.0 (0) | 0.0 (0) |
| Liverworts | *Fuscocephaloziopsis albescens* | MX.44175 | *Fuscocephaloziopsis albescens* | 0.1 (5) | 0.0 (6) | 0.1 (3) | 0.0 (0) | 0.0 (0) | 0.0 (0) |
| Liverworts | *Fuscocephaloziopsis* sp. | MX.323825 | *Fuscocephaloziopsis* cf. *lunulifolia* | 0.0 (0) | 0.0 (0) | 0.0 (0) | 0.0 (1) | 0.0 (0) | 0.0 (3) |
| Liverworts | *Fuscocephaloziopsis lunulifolia* | MX.44276 | *Fuscocephaloziopsis lunulifolia* | 0.0 (0) | 0.0 (0) | 0.0 (0) | 0.0 (4) | 0.0 (6) | 0.0 (3) |
| Liverworts | *Fuscocephaloziopsis pleniceps* | MX.44278 | *Fuscocephaloziopsis pleniceps* | 0.0 (5) | 0.0 (0) | 0.0 (9) | 0.1 (21) | 0.1 (14) | 0.1 (28) |
| Liverworts | *Harpanthus flotovianus* | MX.44313 | *Harpanthus flotovianus* | 0.1 (5) | 0.0 (0) | 0.1 (9) | 0.5 (27) | 0.6 (20) | 0.3 (33) |
| Branching mosses | *Hylocomiastrum pyrenaicum* | MX.43666 | *Hylocomiastrum pyrenaicum* | 0.0 (0) | 0.0 (0) | 0.0 (0) | 0.0 (8) | 0.0 (11) | 0.0 (6) |
| Branching mosses | *Hylocomium splendens* | MX.43668 | *Hylocomium splendens* | 0.0 (0) | 0.0 (0) | 0.0 (0) | 1.9 (15) | 0.7 (9) | 3.1 (22) |
| Liverworts | *Jungermannia pumila* | MX.44328 | *Jungermannia pumila* | 0.0 (5) | 0.0 (9) | 0.0 (0) | 0.0 (0) | 0.0 (0) | 0.0 (0) |
| Unbranching mosses | *Kiaeria glacialis* | MX.43687 | *Kiaeria glacialis* | 0.1 (8) | 0.0 (0) | 0.2 (16) | 0.0 (0) | 0.0 (0) | 0.0 (0) |
| Branching mosses | *Loeskypnum badium* | MX.43699 | *Loeskypnum badium* | 12.4 (61) | 5.3 (59) | 19.4 (62) | 0.0 (0) | 0.0 (0) | 0.0 (0) |
| Liverworts | *Lophozia ventricosa* coll. | MX.5007895 | *Lophozia ventricosa* coll. | 0.0 (3) | 0.0 (3) | 0.0 (3) | 0.2 (7) | 0.3 (3) | 0.1 (11) |
| Liverworts | *Lophozia wenzelii* | MX.44361 | *Lophozia wenzelii* | 0.0 (0) | 0.0 (0) | 0.0 (0) | 0.0 (1) | 0.0 (3) | 0.0 (0) |
| Liverworts | *Lophoziopsis* sp. | MX.324420 | *Lophoziopsis* cf. *polaris* | 0.0 (0) | 0.0 (0) | 0.0 (0) | 0.0 (7) | 0.1 (14) | 0.0 (0) |
| Liverworts | *Marchantia polymorpha* | MX.44366 | *Marchantia polymorpha* | 0.0 (0) | 0.0 (0) | 0.0 (0) | 0.1 (6) | 0.1 (3) | 0.1 (8) |
| Unbranching mosses | *Meesia uliginosa* | MX.43703 | *Meesia uliginosa* | 0.1 (9) | 0.0 (12) | 0.1 (6) | 0.0 (0) | 0.0 (0) | 0.0 (0) |
| Liverworts | *Moerckia flotoviana* | MX.323620 | *Moerckia flotoviana* | 0.0 (2) | 0.0 (3) | 0.0 (0) | 0.0 (0) | 0.0 (0) | 0.0 (0) |
| Liverworts | *Mylia anomala* | MX.44378 | *Mylia anomala* | 0.0 (0) | 0.0 (0) | 0.0 (0) | 0.0 (1) | 0.0 (3) | 0.0 (0) |
| Liverworts | *Nardia geoscyphus* | MX.44381 | *Nardia geoscyphus* | 0.0 (2) | 0.0 (3) | 0.0 (0) | 0.0 (0) | 0.0 (0) | 0.0 (0) |
| Liverworts | *Nardia* sp. | MX.44125 | *Nardia* sp. | 0.0 (2) | 0.0 (3) | 0.0 (0) | 0.0 (0) | 0.0 (0) | 0.0 (0) |
| Liverworts | *Obtusifolium obtusum* | MX.44355 | *Obtusifolium obtusum* | 0.0 (0) | 0.0 (0) | 0.0 (0) | 0.4 (11) | 0.6 (6) | 0.1 (17) |
| Liverworts | *Odontoschisma elongatum* | MX.44386 | *Odontoschisma elongatum* | 0.5 (27) | 0.3 (28) | 0.6 (25) | 0.0 (8) | 0.0 (9) | 0.0 (8) |
| Unbranching mosses | *Oncophorus demetrii* | MX.4985833 | *Oncophorus demetrii* | 0.0 (2) | 0.0 (3) | 0.0 (0) | 0.0 (0) | 0.0 (0) | 0.0 (0) |
| Unbranching mosses | *Oncophorus integerrimus* | MX.4985813 | *Oncophorus integerrimus* | 0.0 (2) | 0.0 (3) | 0.0 (0) | 0.0 (0) | 0.0 (0) | 0.0 (0) |
| Unbranching mosses | *Oncophorus sinensis* | MX.200501 | *Oncophorus sinensis* | 0.0 (11) | 0.1 (12) | 0.0 (9) | 0.0 (0) | 0.0 (0) | 0.0 (0) |
| Unbranching mosses | *Oncophorus* sp. | MX.43393 | *Oncophorus* sp. | 0.0 (2) | 0.0 (0) | 0.0 (3) | 0.0 (0) | 0.0 (0) | 0.0 (0) |
| Unbranching mosses | *Oncophorus virens* | MX.43726 | *Oncophorus virens* | 0.0 (3) | 0.0 (3) | 0.0 (3) | 0.0 (0) | 0.0 (0) | 0.0 (0) |
| Unbranching mosses | *Oncophorus wahlenbergii* | MX.43727 | *Oncophorus wahlenbergii* | 0.3 (9) | 0.5 (9) | 0.1 (9) | 0.0 (0) | 0.0 (0) | 0.0 (0) |
| Unbranching mosses | *Paludella squarrosa* | MX.43752 | *Paludella squarrosa* | 6.2 (34) | 4.6 (31) | 7.8 (38) | 2.1 (24) | 3.4 (34) | 0.8 (14) |
| Liverworts | *Pellia* sp. | MX.44157 | *Pellia* sp. | 0.0 (0) | 0.0 (0) | 0.0 (0) | 0.1 (24) | 0.2 (26) | 0.1 (22) |
| Unbranching mosses | *Philonotis fontana* | MX.43761 | *Philonotis fontana* | 0.0 (0) | 0.0 (0) | 0.0 (0) | 0.0 (7) | 0.0 (3) | 0.0 (11) |
| Unbranching mosses | *Philonotis tomentella* | MX.43763 | *Philonotis tomentella* | 0.0 (0) | 0.0 (0) | 0.0 (0) | 0.4 (3) | 0.7 (6) | 0.0 (0) |
| Unbranching mosses | *Plagiomnium ellipticum* | MX.43880 | *Plagiomnium ellipticum* | 0.0 (0) | 0.0 (0) | 0.0 (0) | 0.1 (6) | 0.3 (11) | 0.0 (0) |
| Branching mosses | *Plagiothecium* sp. | MX.43441 | *Plagiothecium* sp. | 0.0 (0) | 0.0 (0) | 0.0 (0) | 0.0 (1) | 0.0 (0) | 0.0 (3) |
| Branching mosses | *Pleurozium schreberi* | MX.43901 | *Pleurozium schreberi* | 0.0 (0) | 0.0 (0) | 0.0 (0) | 0.3 (1) | 0.0 (0) | 0.6 (3) |
| Unbranching mosses | *Pohlia* sp. | MX.43348 | *Pohlia* cf. *nutans* | 0.0 (2) | 0.0 (3) | 0.0 (0) | 0.0 (0) | 0.0 (0) | 0.0 (0) |
| Unbranching mosses | *Pohlia nutans* | MX.43922 | *Pohlia nutans* | 0.0 (2) | 0.0 (3) | 0.0 (0) | 0.0 (0) | 0.0 (0) | 0.0 (0) |
| Unbranching mosses | *Pohlia* sp. | MX.43348 | *Pohlia* sp. | 0.0 (3) | 0.0 (3) | 0.0 (3) | 0.0 (15) | 0.0 (14) | 0.0 (17) |
| Unbranching mosses | *Polytrichastrum alpinum* | MX.43927 | *Polytrichastrum alpinum* | 0.0 (6) | 0.0 (6) | 0.0 (6) | 0.4 (7) | 0.7 (6) | 0.1 (8) |
| Unbranching mosses | *Polytrichum commune* | MX.43933 | *Polytrichum commune* | 0.0 (0) | 0.0 (0) | 0.0 (0) | 2.3 (21) | 2.9 (26) | 1.7 (17) |
| Unbranching mosses | *Polytrichum strictum* | MX.43938 | *Polytrichum strictum* | 0.0 (0) | 0.0 (0) | 0.0 (0) | 0.0 (3) | 0.0 (6) | 0.0 (0) |
| Unbranching mosses | *Pseudobryum cinclidioides* | MX.43941 | *Pseudobryum cinclidioides* | 0.0 (0) | 0.0 (0) | 0.0 (0) | 0.8 (13) | 1.1 (14) | 0.5 (11) |
| Liverworts | *Ptilidium ciliare* | MX.44180 | *Ptilidium ciliare* | 0.0 (2) | 0.0 (0) | 0.0 (3) | 0.0 (1) | 0.0 (3) | 0.0 (0) |
| Unbranching mosses | *Ptychostomum pseudotriquetrum* | MX.43464 | *Ptychostomum pseudotriquetrum* | 0.0 (2) | 0.0 (3) | 0.0 (0) | 0.6 (23) | 0.6 (23) | 0.7 (22) |
| Unbranching mosses | *Ptychostomum* sp. | MX.313544 | *Ptychostomum* sp. | 0.0 (0) | 0.0 (0) | 0.0 (0) | 0.0 (1) | 0.0 (0) | 0.0 (3) |
| Unbranching mosses | *Ptychostomum weigelii* | MX.43475 | *Ptychostomum weigelii* | 0.0 (0) | 0.0 (0) | 0.0 (0) | 0.0 (4) | 0.0 (0) | 0.0 (8) |
| Unbranching mosses | *Rhizomnium pseudopunctatum* | MX.43976 | *Rhizomnium pseudopunctatum* | 0.0 (8) | 0.0 (3) | 0.1 (12) | 8.7 (52) | 10.4 (57) | 7.1 (47) |
| Liverworts | *Riccardia* sp. | MX.44111 | *Riccardia* sp. | 0.0 (2) | 0.0 (0) | 0.0 (3) | 0.0 (1) | 0.0 (3) | 0.0 (0) |
| Liverworts | *Saccobasis polita* | MX.44231 | *Saccobasis polita* | 2.3 (9) | 2.9 (9) | 1.7 (9) | 0.3 (4) | 0.5 (6) | 0.0 (3) |
| Branching mosses | *Sanionia uncinata* | MX.43988 | *Sanionia uncinata* | 0.4 (12) | 0.5 (9) | 0.3 (16) | 0.2 (27) | 0.1 (31) | 0.3 (22) |
| Branching mosses | *Sarmentypnum exannulatum* | MX.214629 | *Sarmentypnum exannulatum* | 0.6 (11) | 0.0 (6) | 1.3 (16) | 0.0 (3) | 0.0 (0) | 0.0 (6) |
| Branching mosses | *Sarmentypnum procerum* | MX.43862 | *Sarmentypnum procerum* | 6.0 (44) | 9.8 (56) | 2.3 (31) | 0.3 (3) | 0.7 (6) | 0.0 (0) |
| Branching mosses | *Sarmentypnum sarmentosum* | MX.214631 | *Sarmentypnum sarmentosum* | 22.7 (78) | 19.2 (72) | 26.1 (84) | 1.5 (8) | 2.0 (9) | 1.0 (8) |
| Liverworts | *Scapania* sp. | MX.44142 | *Scapania* cf. *irrigua* | 0.0 (3) | 0.0 (0) | 0.0 (6) | 0.1 (6) | 0.2 (9) | 0.0 (3) |
| Liverworts | *Scapania* sp. | MX.44142 | *Scapania* cf. *irrigua* subsp. *rufescens* | 0.1 (2) | 0.1 (3) | 0.0 (0) | 0.3 (4) | 0.0 (3) | 0.6 (6) |
| Liverworts | *Scapania hyperborea* | MX.44211 | *Scapania hyperborea* | 0.4 (30) | 0.2 (28) | 0.5 (31) | 0.0 (1) | 0.0 (0) | 0.0 (3) |
| Liverworts | *Scapania irrigua* | MX.44212 | *Scapania irrigua* | 0.0 (0) | 0.0 (0) | 0.0 (0) | 0.0 (4) | 0.1 (9) | 0.0 (0) |
| Liverworts | *Scapania irrigua* subsp. *irrigua* | MX.214528 | *Scapania irrigua* subsp. *irrigua* | 0.2 (3) | 0.0 (3) | 0.3 (3) | 0.0 (0) | 0.0 (0) | 0.0 (0) |
| Liverworts | *Scapania irrigua* subsp. *rufescens* | MX.214529 | *Scapania irrigua* subsp. *rufescens* | 0.0 (0) | 0.0 (0) | 0.0 (0) | 0.0 (1) | 0.0 (0) | 0.0 (3) |
| Liverworts | *Scapania* sp. | MX.44142 | *Scapania* sp. | 0.0 (5) | 0.0 (0) | 0.0 (9) | 0.0 (3) | 0.0 (3) | 0.0 (3) |
| Liverworts | *Schljakovia kunzeana* | MX.44254 | *Schljakovia kunzeana* | 1.9 (12) | 0.5 (6) | 3.4 (19) | 0.6 (21) | 0.0 (11) | 1.1 (31) |
| Branching mosses | *Sciuro-hypnum curtum* | MX.214713 | *Sciuro-hypnum curtum* | 0.0 (0) | 0.0 (0) | 0.0 (0) | 1.7 (7) | 0.0 (0) | 3.3 (14) |
| Branching mosses | *Sciuro-hypnum reflexum* | MX.200506 | *Sciuro-hypnum reflexum* | 0.0 (0) | 0.0 (0) | 0.0 (0) | 0.1 (1) | 0.0 (0) | 0.1 (3) |
| Branching mosses | *Sciuro-hypnum starkei* | MX.200467 | *Sciuro-hypnum starkei* | 0.0 (0) | 0.0 (0) | 0.0 (0) | 0.3 (1) | 0.0 (0) | 0.6 (3) |
| Branching mosses | *Scorpidium cossonii* | MX.44017 | *Scorpidium cossonii* | 5.1 (14) | 10.2 (28) | 0.0 (0) | 0.0 (1) | 0.0 (3) | 0.0 (0) |
| Branching mosses | *Scorpidium revolvens* | MX.44018 | *Scorpidium revolvens* | 12.5 (48) | 18.5 (62) | 6.4 (34) | 0.0 (4) | 0.0 (6) | 0.0 (3) |
| Branching mosses | *Scorpidium scorpioides* | MX.44019 | *Scorpidium scorpioides* | 7.1 (20) | 7.0 (25) | 7.2 (16) | 0.0 (0) | 0.0 (0) | 0.0 (0) |
| *Sphagnum* | *Sphagnum angustifolium* | MX.44030 | *Sphagnum angustifolium* | 0.1 (2) | 0.0 (0) | 0.2 (3) | 4.0 (20) | 3.7 (20) | 4.3 (19) |
| *Sphagnum* | *Sphagnum centrale* | MX.44036 | *Sphagnum centrale* | 0.0 (0) | 0.0 (0) | 0.0 (0) | 0.1 (7) | 0.1 (9) | 0.2 (6) |
| *Sphagnum* | *Sphagnum fallax* | MX.44041 | *Sphagnum fallax* | 0.0 (0) | 0.0 (0) | 0.0 (0) | 0.4 (3) | 0.9 (6) | 0.0 (0) |
| *Sphagnum* | *Sphagnum fimbriatum* | MX.44042 | *Sphagnum fimbriatum* | 0.0 (0) | 0.0 (0) | 0.0 (0) | 0.1 (6) | 0.0 (0) | 0.3 (11) |
| *Sphagnum* | *Sphagnum girgensohnii* | MX.44045 | *Sphagnum girgensohnii* | 0.0 (0) | 0.0 (0) | 0.0 (0) | 4.3 (14) | 1.7 (6) | 6.8 (22) |
| *Sphagnum* | *Sphagnum lindbergii* | MX.44049 | *Sphagnum lindbergii* | 0.1 (3) | 0.0 (0) | 0.2 (6) | 0.0 (0) | 0.0 (0) | 0.0 (0) |
| *Sphagnum* | *Sphagnum papillosum* | MX.44055 | *Sphagnum papillosum* | 0.0 (0) | 0.0 (0) | 0.0 (0) | 1.3 (11) | 1.2 (11) | 1.3 (11) |
| *Sphagnum* | *Sphagnum russowii* | MX.44061 | *Sphagnum russowii* | 0.0 (0) | 0.0 (0) | 0.0 (0) | 0.6 (6) | 0.1 (3) | 1.1 (8) |
| *Sphagnum* | *Sphagnum subsecundum* | MX.44065 | *Sphagnum subsecundum* | 0.6 (6) | 1.3 (12) | 0.0 (0) | 0.0 (4) | 0.0 (6) | 0.1 (3) |
| *Sphagnum* | *Sphagnum teres* | MX.44067 | *Sphagnum teres* | 2.0 (11) | 3.1 (12) | 0.8 (9) | 4.1 (30) | 1.9 (29) | 6.2 (31) |
| *Sphagnum* | *Sphagnum warnstorfii* | MX.44069 | *Sphagnum warnstorfii* | 2.7 (17) | 1.3 (12) | 4.2 (22) | 38.1 (86) | 37.8 (94) | 38.4 (78) |
| Unbranching mosses | *Splachnum vasculosum* | MX.44076 | *Splachnum vasculosum* | 0.0 (6) | 0.0 (6) | 0.0 (6) | 0.0 (0) | 0.0 (0) | 0.0 (0) |
| Branching mosses | *Straminergon stramineum* | MX.44078 | *Straminergon stramineum* | 2.1 (48) | 2.1 (31) | 2.0 (66) | 3.0 (55) | 3.7 (57) | 2.4 (53) |
| Unbranching mosses | *Tayloria* sp. | MX.43306 | *Tayloria* cf. *lingulata* | 0.0 (2) | 0.0 (0) | 0.0 (3) | 0.0 (0) | 0.0 (0) | 0.0 (0) |
| Unbranching mosses | *Tayloria lingulata* | MX.44083 | *Tayloria lingulata* | 0.1 (16) | 0.2 (19) | 0.1 (12) | 0.0 (0) | 0.0 (0) | 0.0 (0) |
| Branching mosses | *Tomentypnum nitens* | MX.44102 | *Tomentypnum nitens* | 0.0 (0) | 0.0 (0) | 0.0 (0) | 6.7 (59) | 7.7 (69) | 5.6 (50) |
| Liverworts | *Trilophozia quinquedentata* | MX.44232 | *Trilophozia quinquedentata* | 0.2 (5) | 0.0 (0) | 0.4 (9) | 1.3 (51) | 0.8 (49) | 1.9 (53) |
| Liverworts | Jungermanniales sp. | MX.70079 | cf. *Gymnocolea inflata* | 0.0 (2) | 0.0 (0) | 0.0 (3) | 0.0 (0) | 0.0 (0) | 0.0 (0) |
| Lichens | | | | | | | | | |
|  | *Cetraria islandica* subsp. *crispiformis* | MX.67627 | *Cetraria islandica* subsp. *crispiformis* | 0.0 (2) | 0.0 (0) | 0.0 (3) | 0.0 (0) | 0.0 (0) | 0.0 (0) |
|  | *Cladonia* sp. | MX.67008 | *Cladonia* sp. | 0.0 (0) | 0.0 (0) | 0.0 (0) | 0.0 (1) | 0.0 (3) | 0.0 (0) |

**Supplementary Methods S1. Measurements of the chemical properties of mire water**

Data on the chemical properties of the mire water were collected from every sample plot with available water. Measurements and samples were primarily obtained from pipe wells (Tahvanainen & Tuomaala, 2003) or, if well water was unavailable, from surface water. The pipe wells consisted of plastic pipes (30 mm diameter with 4.5 mm perforations) inserted either to the maximum peat depth or to a depth of 50 cm if the peat layer was thicker. In the field, we measured unaerated pH and electrical conductivity (EC, µS/cm) using a Hanna Instruments (Woonsocket, Rhode Island, United States) HI98129 Low Range pH/Conductivity/TDS Tester.

Additionally, from one representative sample plot per grazing treatment within each mire, we measured aerated pH and alkalinity (ppm CaCO_3_) and collected water samples which were refrigerated until laboratory analysis. Aerated pH was measured after 15 minutes of aeration with a small, battery-powered aquarium pump to standardize CO2 concentration (Tahvanainen & Tuomaala, 2003). Alkalinity was measured using a Hanna Instruments (Woonsocket, Rhode Island, United States) HI775 Freshwater Alkalinity Colorimeter from water filtered through a 0.45 μm hydrophilic PVDF syringe filter. Water samples were filtered using the same method to later determine dissolved organic carbon (DOC, mg/L), inorganic carbon (IC, mg/L), calcium (Ca, mg/L), and magnesium (Mg, mg/L) in the laboratory. Element concentrations were analyzed using inductively coupled plasma optical emission spectroscopy (ICP-OES).

Field-determined representativeness groups were established based on the spatial arrangement of transects, water flow, and vegetation, with extra measurements (aerated pH and alkalinity) and samples taken when it was evident that single-plot data could not be applied to all plots within a treatment. Consequently, average values for the water variables were calculated per grazing treatment per mire (or based on the representativeness groups) and assigned to each sample plot, constituting the final dataset used for analyses. This approach enabled assigning water chemistry variables for all plots regardless of the water availability at the sampling time by assuming spatial homogeneity in water chemistry across these scales, which was corroborated by the field pH and EC measurements, as well as vegetation and water flow observations.

**Supplementary Methods S2. Bayesian modelling workflow**

The main rationale and workflow of the modelling approach used in all our univariate models are described in Section 2.3.1 of the main text. Here, we provide the exact model specifications, prior distributions, and procedures used for model diagnostics, cross-validation, model averaging, and predictive inference.

For each variable, we fitted six candidate models to represent alternative hypotheses regarding environmental variation among sampling plots. All models included the main effects of grazing and mire site type (MST) together with their interaction, with M1 (base model) including only this shared population-level (“fixed”) structure. Environmental variation was represented by water table level (WTL), electrical conductivity (EC), or both. Models M2–M4 included additive effects of WTL (M2), EC (M3), or both (M4), whereas models M5–M6 additionally included a WTL × MST × grazing interaction; M6 further included an additive EC effect. All candidate models (M1–M6) shared the same group-level (“random”) effect structure reflecting the hierarchical sampling design: mire ID and transect ID nested within mire were included as random intercepts. A corresponding null model, differing only by the absence of population-level effects (i.e., an intercept-only mixed-effects model), was fitted as a baseline for predictive-performance comparisons. Continuous predictors (WTL and EC) were standardized to a mean of zero and a standard deviation of one before model fitting.

For the Shannon diversity index, we used a gaussian family with identity link; for height variables, we used a gamma family with log link; for species richness, we used a negative binomial (NB) family with log link; and for cover variables, Simpson diversity and Pielou’s evenness, we used an xbeta family (extended-support beta, XBX, allowing [0, 1] responses; Kosmidis & Zeileis, 2026) with probit link. Models were fitted with 8 MCMC chains, each run for 3,000 iterations, with a burn-in of the first 2,000 iterations, resulting in 8,000 posterior samples.

We verified good convergence by ensuring that Rhat ≤ 1.01, effective sample sizes (ESS, bulk and tail) were ≥ 1000, and no divergent transitions were present. For one group-level standard deviation parameter (model M6 of bare peat cover), bulk ESS was slightly lower (952), but this parameter was not critical for the inference and all other diagnostics indicated good convergence.

We checked model fits to the data using several different posterior predictive checks, including density of the predictive distributions, predictive errors, and predictive intervals for the whole data and grouped by MSTs and study sites (mire IDs); in addition, for the whole data, we checked empirical cumulative distribution functions (ECDFs), means, standard deviations, maximum and minimum values, skewness, and proportions of zeros and ones (for applicable models). Further, we used leave-one-out cross validation probability integral transforms (LOO-PIT) for a more robust test of model calibration (Gabry et al., 2019), checking overlays, QQ-plots and ECDF-plots. Calculation of the leave-one-out cross validation (Vehtari et al., 2017) was based on Pareto smoothed importance sampling (PSIS), with moment matching applied when needed to ensure that Pareto 𝑘 values were predominantly below 0.7 (Paananen et al., 2021; Vehtari et al., 2024), and it was conducted using the R package *loo* version 2.9.0 (Vehtari et al., 2025). Although posterior predictive checks suggested slight miscalibration in some models, we ensured the models could generate data resembling the observed data and be used meaningfully for inference.

We specified weakly informative, regularizing custom priors (Table S2) based on prior predictive checks to ensure that most prior mass corresponded to ecologically plausible effect sizes (regression coefficients) and predictions on the response scale, while still allowing for extreme outcomes (Wesner & Pomeranz, 2021). Prior sensitivity was assessed by comparing these models with otherwise identical models fitted using the default priors of the R package *brms* version 2.23.0 (Bürkner, 2017, 2018). Default priors occasionally led to poor MCMC convergence, particularly for some xbeta and NB models, due to problematic distributional parameters (i.e., shape approaching extreme values in NB models, or strong correlations between φ and κ in xbeta models). Despite these issues, predictions on the response scale were robust to prior specification, as confirmed by posterior predictive checks and conditional effect plots. Similarly, marginal Bayesian R² values (Gelman et al., 2019) were generally comparable between custom and default prior models, with small and uncertain differences (standardized difference ΔST < 0.50 and its probability of direction ΔST*_pd_* < 0.70). Slight prior sensitivity in marginal R² was observed for models of Poaceae–Juncaceae cover sum (ΔST < 0.77 and ΔST*_pd_* < 0.77). Prior sensitivities in individual parameter estimates were somewhat larger, as expected, but remained generally negligible (ΔST < 1 or ΔST*_pd_* < 0.70). Stronger prior sensitivity was limited to a subset of models, particularly those with three-way interactions (M5–M6 for dwarf birch height; max. ΔST = 1.41, ΔST*_pd_* = 0.92) and some xbeta models also without such interactions (M1–M6 for Poaceae–Juncaceae cover sum; max. ΔST = 1.72, ΔST*_pd_* = 0.98). These cases were associated with high multicollinearity among regression coefficients (maximum pairwise correlations > 0.99) and, for models of Poaceae–Juncaceae cover sum, poor convergence under default priors. Custom priors reduced parameter correlations and improved model convergence across all models, enhancing parameter identifiability and producing more stable predictions.

We evaluated the predictive adequacy of environmentally controlled models (M2–M6) relative to the shared base structure derived from the natural experiment (M1) via cross-validation-based model selection and averaging (Dormann et al., 2018). We applied eight‑fold cross‑validation with folds defined by mire ID and quantified predictive performance using the expected log predictive density (ELPD), which measures how well a model is expected to predict new observations. Because cross validation of models M2 and M4 for bryophyte layer cover, model M3 for *Sphagnum* cover sum, and models M2–M4 for branching mosses cover sum did not converge, they were excluded from the model averaging.

To assess whether a single model from M1-M6 could be identified, we compared differences in cross‑validated ELPD relative to the model with the highest ELPD (ELPD_DIFF) and their associated standard errors (SE_DIFF). If alternative models exhibited small ELPD differences (|ELPD_DIFF| < 4 or < 2 × SE_DIFF), there was no evidence in favor of a single best model (Sivula et al., 2025; Vehtari et al., 2017). When a single model clearly outperformed the others based on ELPD comparison, it was assigned a weight of one, while the discarded models were assigned a weight of zero. When no single model could be identified, models with near‑equivalent predictive performance were averaged using pseudo‑Bayesian model averaging with Bayesian bootstrap (pseudo‑BMA+) to obtain stable model weights without interpreting any single model as the true data‑generating process (Yao et al., 2018). Although Bayesian stacking is generally recommended in this setting (Yao et al., 2018), we used pseudo-BMA+ as a computationally simpler and more numerically stable alternative.

Analogous cross-validation was performed for the null model, which was used solely as a baseline and was not included in model selection or averaging. Predictive performance was assessed by comparing the cross-validated ELPD of candidate models (M1–M6) with that of the null model to classify response variables according to the support for predictor effects (good, moderate, and no predictive performance), using the ELPD criteria described above. Good predictive performance indicated that at least one candidate model clearly outperformed the null model. Moderate predictive performance indicated that candidate models were not clearly distinguishable from the null model, suggesting no evidence that the predictors improved predictive performance beyond the hierarchical sampling structure alone. No predictive performance indicated that the null model outperformed all candidate models. Model weights of M1–M6 and predictive performance classification are given in Table S3.

All reported response-scale grazing effects, probabilities of direction (*pd*), and marginal Bayesian R² values (Gelman et al., 2019) were subsequently derived from the predictive distribution of the weighted model ensemble. Grazing effects were defined as differences between grazing treatments and evaluated as functions of covariates interacting with grazing (MST, WTL). Because EC was included only as an additive covariate and does not affect these contrasts, it was fixed at its MST-specific mean value (56 µS/cm for brown-moss flark fens and 50 µS/cm for *Sphagnum warnstorfii* fens). The interaction between grazing and MST was defined as the difference in grazing effects between MSTs. The interaction of grazing with WTL and MST was defined on the response scale by calculating MST-specific slopes of the grazing effect along WTL between its MST-specific minimum and maximum values, and by comparing these slopes between MSTs. To account for a potentially weak interaction with WTL, results were also evaluated without conditioning on WTL, fixing it at its MST-specific mean value (-5 cm for brown-moss flark fens and -16 cm for *S. warnstorfii fens*). Only these results are presented for response variables showing no evidence of an MST-specific WTL effect or a WTL × MST interaction (*pd* < 0.75). We note that *pd*-values for these interactions may fall below 0.5 when the sum of the corresponding three-way interaction model weights is less than 1, in which case part of the posterior mass for the interaction is exactly zero. The interactions with WTL were treated as exploratory, aiming to better characterize how grazing effects vary across MSTs.

**Table S2.** **Prior distributions (planned with prior predictive checks) of the univariate Bayesian models.**

| **Response variables (y)** | **Model family (link)** | **Parameter** | **Prior distribution** |
| --- | --- | --- | --- |
| Shannon diversity indices  (SDs: 0.45–0.64) | Gaussian (identity) | Population-level effects β | β ~ Normal(0, 0.5) |
|  |  | Intercept β_0_ | β_0_ ~ Student-*t*(3, $m_{y}$, 0.7) |
|  |  | Group-level SDs σ_group_ | σ_group_ ~ Exponential(6) |
|  |  | Residual SD σ | σ ~ Exponential(6) |
| Height variables | Gamma (log) | Population-level effects β | β ~ Normal(0, 0.7) |
|  |  | Intercept β_0_ | β_0_ ~ Student-*t*(3, $m_{y}$, 1) |
|  |  | Group-level SDs σ_group_ | σ_group_ ~ Exponential(3) |
|  |  | Shape parameter α | α ~ Gamma(1.2, 0.15) |
| Species richness variables | Negative binomial (log) | Population-level effects β | β ~ Normal(0, 0.7) |
|  |  | Intercept β_0_ | β_0_ ~ Student-*t*(3, $m_{y}$, 1) |
|  |  | Group-level SDs σ_group_ | σ_group ~ Exponential(3) |
|  |  | Overdispersion parameter (shape) φ | φ ~ Gamma(1.01, 0.005) |
| Cover variables, Simpson diversity and Pielou’s evenness indices | Xbeta (probit) | Population-level effects β | β ~ Normal(0, 1.2) |
|  |  | Intercept β_0_ | β_0_ ~ Student-*t*(3, $m_{y}$, 1.5) |
|  |  | Group-level SDs σ_group_ | σ_group_ ~ Exponential(2) |
|  |  | Precision parameter φ | φ ~ Gamma(2, 0.3) |
|  |  | Exceedance parameter κ | κ ~ Gamma(0.5, 15) |

Note: Normal distributions are parameterized by mean and standard deviation, Student-*t* distributions by degrees of freedom, location, and scale, and Gamma distributions by shape and rate. σ_group_ denotes the standard deviation (SD) of a group-level intercept; identical priors were assigned to mire ID and transect ID, with transect ID nested within mire ID. $m_{y}$ denotes the median response ($y$) on the link scale and was used as the location parameter of the intercept prior. For Gaussian models, $m_{y}=\mathrm{median}(y)$. For Gamma and negative binomial models, $m_{y}=\mathrm{median}[\log(y)]$, with zero values replaced by 0.01 before transformation. For xbeta models, $m_{y}=\mathrm{median}[\Phi^{-1}(y)]$, where values of 0 and 1 were replaced by 0.001 and 0.999, respectively, solely for prior construction.

**Table S3. Model weights and predictive performance.** Weights of candidate models (M1–M6) based on pseudo-Bayesian model averaging with Bayesian bootstrap (pseudo-BMA+), and predictive performance classification based on the comparison of cross-validated ELPD of candidate models with that of the null model (see details in Supplementary Methods S2). All candidate models included a baseline grazing × mire site type (MST) interaction. Model fixed structures: M1 = baseline only; M2 = M1 + water table level (WTL); M3 = M1 + electrical conductivity (EC); M4 = M1 + WTL + EC; M5 = WTL × MST × grazing; M6 = M5 + EC. The NA values denote candidate models for which cross-validation did not converge, leading to their exclusion from the model-averaging procedure.

| **Response variable** | **M1** | **M2** | **M3** | **M4** | **M5** | **M6** | **Predictive performance** |
| --- | --- | --- | --- | --- | --- | --- | --- |
| Species richness | 0.21 | 0 | 0 | 0 | 0.79 | 0 | good |
| Species richness (vasc.) | 0.98 | 0 | 0 | 0 | 0.02 | 0 | good |
| Species richness (bryoph.) | 0 | 0 | 0 | 0 | 1 | 0 | moderate |
| Shannon | 0.88 | 0.01 | 0 | 0 | 0.11 | 0 | good |
| Shannon (vasc.) | 1 | 0 | 0 | 0 | 0 | 0 | good |
| Shannon (bryoph.) | 0.25 | 0.56 | 0 | 0 | 0.19 | 0 | moderate |
| Simpson | 0.69 | 0.18 | 0.04 | 0.01 | 0.07 | 0 | good |
| Simpson (vasc.) | 0.94 | 0 | 0 | 0 | 0.06 | 0 | good |
| Simpson (bryoph.) | 0.39 | 0.53 | 0.02 | 0.02 | 0.04 | 0 | no |
| Pielou's evenness | 0.71 | 0.07 | 0.05 | 0 | 0.16 | 0 | no |
| Pielou's evenness (vasc.) | 1 | 0 | 0 | 0 | 0 | 0 | good |
| Pielou's evenness (bryoph.) | 0.89 | 0.11 | 0 | 0 | 0 | 0 | moderate |
| Bryophyte layer thickness (cm) | 0.58 | 0.31 | 0.05 | 0.05 | 0 | 0 | good |
| Field layer height (cm) | 0.09 | 0 | 0 | 0 | 0.91 | 0 | no |
| Graminoid height (cm) | 0.18 | 0.03 | 0 | 0 | 0.79 | 0 | no |
| Forb height (cm) | 0.04 | 0 | 0.86 | 0 | 0 | 0.1 | good |
| Dwarf shrub height (cm) | 0.56 | 0.22 | 0.09 | 0.1 | 0.03 | 0 | moderate |
| Shrub layer height (cm) | 0.2 | 0.13 | 0.27 | 0.23 | 0.03 | 0.13 | good |
| Grey willow height (cm) | 0.48 | 0.11 | 0.26 | 0.05 | 0.07 | 0.03 | good |
| Dwarf birch height (cm) | 0 | 0.62 | 0 | 0.06 | 0.28 | 0.04 | moderate |
| Bare peat cover | 0 | 0.02 | 0 | 0.05 | 0.48 | 0.45 | good |
| Bryophyte layer cover | 0.45 | NA | 0.29 | NA | 0.11 | 0.15 | no |
| Field layer cover | 1 | 0 | 0 | 0 | 0 | 0 | moderate |
| Graminoid cover | 0.88 | 0.12 | 0 | 0 | 0 | 0 | good |
| Forb cover | 0.35 | 0 | 0.55 | 0 | 0.03 | 0.07 | good |
| Dwarf shrub cover | 0.65 | 0.31 | 0 | 0.04 | 0 | 0 | good |
| Shrub layer cover | 0 | 0.81 | 0 | 0 | 0.19 | 0 | good |
| Grey willow cover | 0.67 | 0.25 | 0 | 0 | 0.08 | 0 | good |
| Dwarf birch cover | 0.37 | 0.45 | 0 | 0.06 | 0.11 | 0 | good |
| Liverwort cover sum | 0.08 | 0 | 0 | 0 | 0.92 | 0 | moderate |
| *Sphagnum* cover sum | 0.65 | 0 | NA | 0.32 | 0 | 0.03 | good |
| Unbranching mosses cover sum | 0.33 | 0.05 | 0.19 | 0.04 | 0.2 | 0.19 | moderate |
| Branching mosses cover sum | 0.89 | NA | NA | NA | 0.11 | 0 | good |
| Cyperaceae cover sum | 0.67 | 0.33 | 0 | 0 | 0 | 0 | good |
| Poaceae–Juncaceae cover sum | 0.7 | 0 | 0 | 0 | 0.3 | 0 | good |

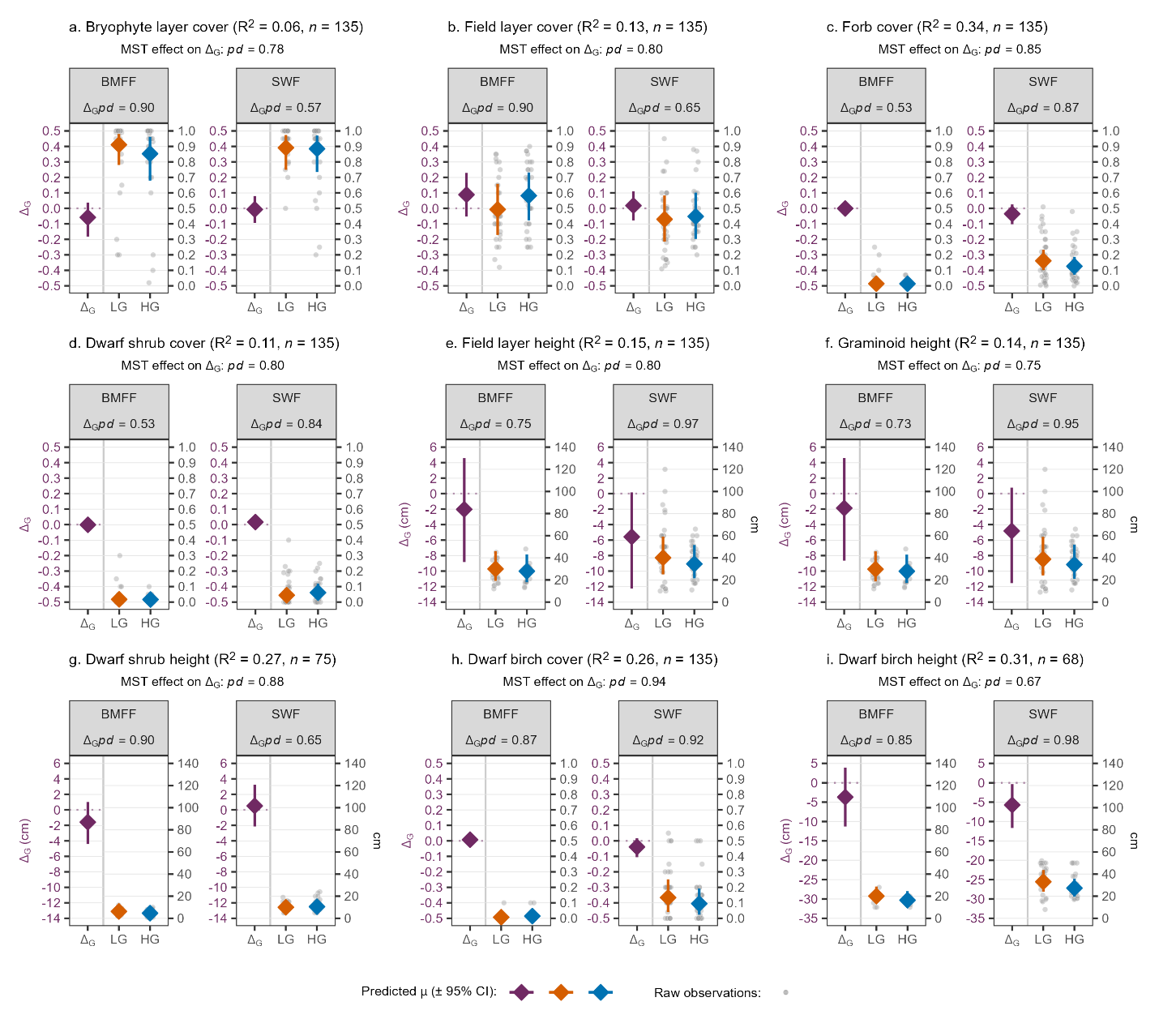

**Figure S1. Vegetation layer variables with tentative, uncertain grazing responses.** Effect of grazing (∆_G_) on the cover and height of different vegetation layers and their subcomponents (bryophyte layer (a), field layer (b–g), and shrub layer (h–i)) for variables showing no or only tentative effects (probability of direction, *pd* < 0.95, or *pd* ≥ 0.95 but with moderate-to-no predictive performance, Table S3). For each response variable, we present model predictions for heavily grazed (HG) and lightly grazed (LG) sites and their difference (∆_G_ = HG − LG) within both mire site types (MSTs)—brown-moss flark fens (BMFFs) and *Sphagnum warnstorfii* fens (SWFs)—and the effect of MST on ∆_G_. R^2^ is the marginal Bayesian R^2^.

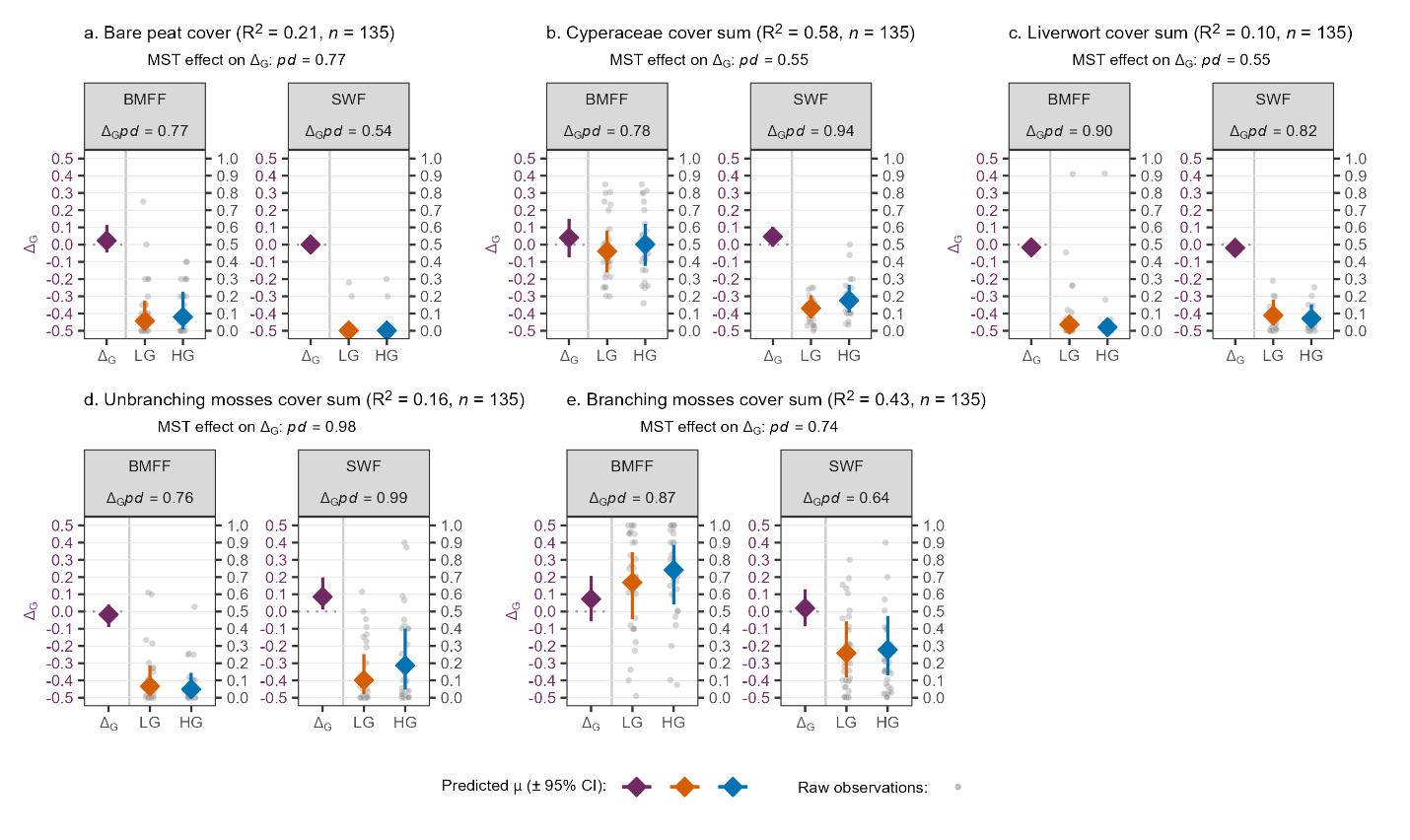

**Figure S2. Tentative, uncertain grazing responses of functional groups and bare peat cover.** Effect of grazing (∆_G_) on the cover of bare peat and functional group cover sums for variables showing no or only tentative effects (probability of direction, *pd* < 0.95, or *pd* ≥ 0.95 but with moderate-to-no predictive performance, Table S3). For each response variable, we present model predictions for heavily grazed (HG) and lightly grazed (LG) sites and their difference (∆_G_ = HG − LG) within both mire site types (MSTs)—brown-moss flark fens (BMFFs) and *Sphagnum warnstorfii* fens (SWFs)—and the effect of MST on ∆_G_. R^2^ is the marginal Bayesian R^2^.

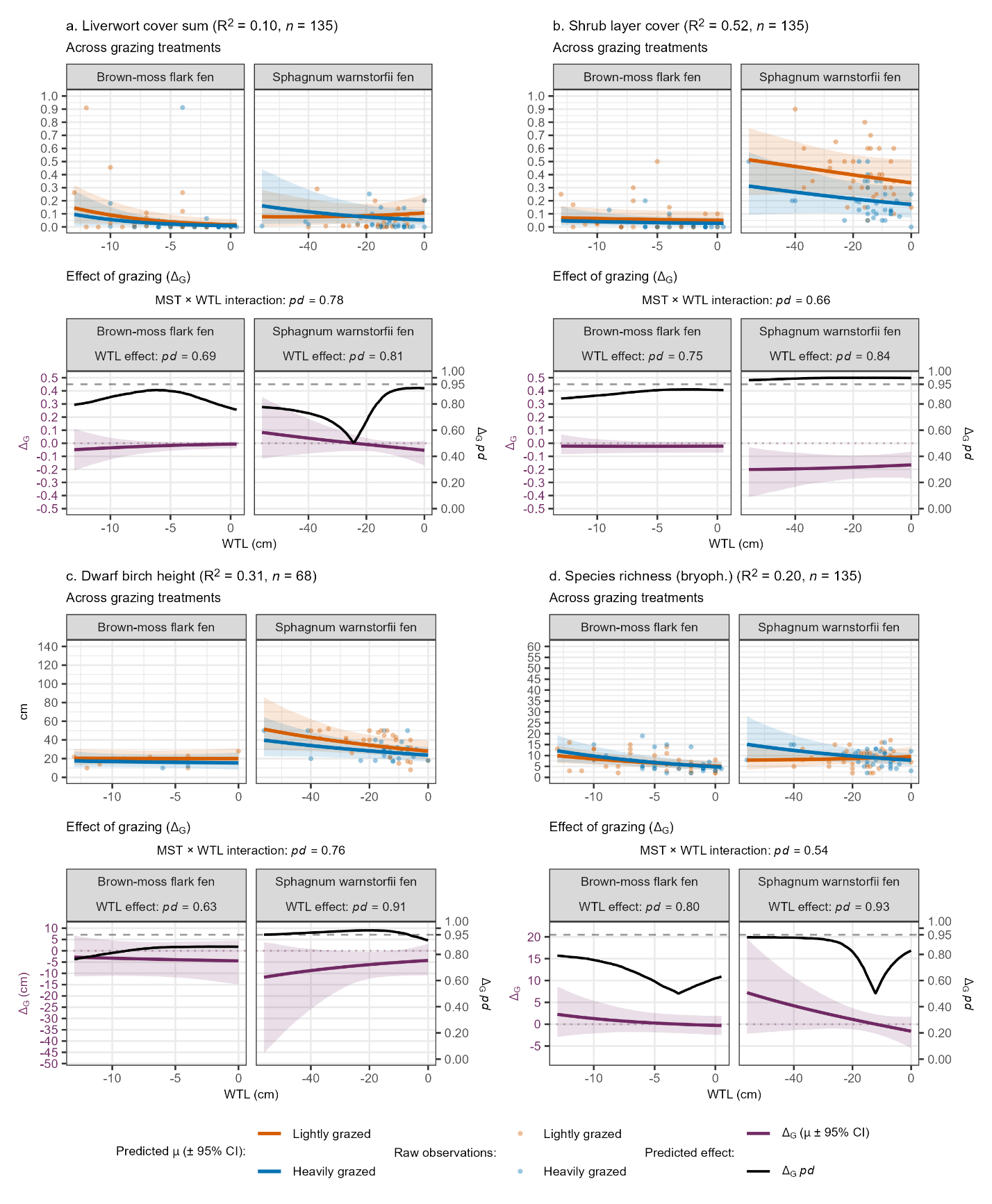

**Figure S3. Variables showing tentative, uncertain water table level effects on grazing responses.** Effect of grazing (∆_G_) for variables showing a tentative effect of water table level (WTL) on ∆_G_ (0.75 ≤ probability of direction, *pd* < 0.95, or *pd* ≥ 0.95 but with moderate-to-no predictive performance, Table S3). For each response variable (including vegetation layers, functional group cover sums, or diversity metrics), we present model predictions for heavily and lightly grazed sites and their difference (∆_G_ = heavily – lightly grazed) within both mire site types (MSTs) as a function of WTL, together with the interactive effect of MST and WTL on ∆_G_. R^2^ is the marginal Bayesian R^2^.
